# Host-attached cell stacks mediate sequential host-to-host transmission in a CPR bacterium

**DOI:** 10.64898/2026.11.30.770303

**Authors:** Martina Herrmann, Josefine Bach, Carmen E. Wurzbacher, Tom Haufschild, Martin Taubert, Christian Jogler, Carl-Eric Wegner, Martin Westermann, Kai Uwe Totsche, Nico Jehmlich, Robert Lehmann, Kirsten Küsel

## Abstract

The mechanisms by which Candidate Phyla Radiation (CPR) bacteria infect and transmit between host cells remain poorly understood because few representatives have been cultivated. Here, we report the co-isolation of a groundwater-derived CPR bacterium, “*Candidatus* Gracilinexa elegans”, with its denitrifying host *Azonexus* sp., as stable co-culture. Using time-resolved microscopy, peptidoglycan incorporation tracking, physiological experiments, and multi-omics analyses, we show that “*Cand.* Gracilinexa elegans” propagates through host-attached cell stacks that mediate sequential host-to-host transmission. Cell division is restricted to the host-attached basal cell, resulting in stack elongation while distal cells establish new infections. Infection reduces host population growth without causing rapid host cell death, indicating a non-lytic mode of host exploitation. Parasite proliferation is tightly coupled to host growth and influenced by nitric oxide availability under denitrifying conditions. These findings establish a mechanistic framework for CPR-host interactions and suggest that host-bound propagation provides an effective strategy for persistence in energy-limited environments.

## Introduction

Candidate Phyla Radiation (CPR) bacteria constitute a major fraction (∼26%) of phylum-level bacterial diversity [1, 2] and are particularly abundant in oligotrophic environments such as groundwater [3, 4, 5]. Many CPR lineages possess highly reduced genomes and limited biosynthetic capabilities [6, 7], suggesting a strong dependence on other organisms. However, the cellular mechanisms underlying their interactions with host organisms remain poorly understood, largely because few representatives have been cultivated.

Mechanistic insights into CPR-host interactions have primarily been obtained from members of *Cand*. Saccharimonadia and *Cand*. Absconditabacterales (class *Cand*. Gracilibacteria). *Cand*. Saccharimonadia typically exhibit an obligate epibiotic lifestyle and infect their hosts via free-swimming progeny cells that attach using type IV pili, often resulting in reduced host growth or eventual host lysis after full parasitic exploitation [8, 9, 10, 11]. In contrast, members of the *Cand*. Absconditabacterales, such as *Cand.* Vampirococcus lugosi, *Cand.* Absconditicoccus praedator, and *Cand*. Strigamonas methylophilicida form multicellular stacks attached to host cells, progressively extracting the host’s cytoplasmic content, likely mediated by lytic enzymes and pore-forming activities [12, 13, 14].

Despite these advances, it remains unclear how CPR bacteria beyond the Saccharimonadia transmit between host cells and coordinate their growth with host physiology. Genomic analyses have identified numerous encoded proteins potentially involved in host attachment, nutrient acquisition, and intercellular interactions [15, 16, 12, 13, 17], yet these predictions have rarely been linked to directly observed infection processes.

We established a stable co-culture of a groundwater-derived CPR bacterium, “*Candidatus* Gracilinexa elegans” strain FG1^T^ (class *Cand*. Gracilibacteria, order BD1-5), with its gammaproteobacterial host *Azonexus* sp.. Using time-resolved microscopy, physiological experiments, and multi-omics analyses, we demonstrate the tight coupling between growth of the CPR bacterium and its host and provide experimental evidence that host-attached cell stacks mediate sequential host-to-host transmission. Our findings provide mechanistic insights into host exploitation, transmission, and growth regulation in a CPR bacterium and establish a framework for understanding how host-dependent microorganisms persist in energy-limited environments.

## Results

### Establishment of a stable CPR-host co-culture from groundwater

Originating from groundwater of a sandstone-dominated fractured porous aquifer in central Germany, we established enrichment cultures under anoxic, nitrate-reducing conditions with hydrogen (H_2_) as electron donor (Supplementary Fig. 1). These conditions reproducibly yielded the co-occurrence of a CPR bacterium together with a gammaproteobacterial host affiliated with *Azonexus* sp. (Supplementary Fig. 2), and a small number of additional community members (Supplementary Fig. 3). Metagenomic sequencing after 70 days of enrichment recovered a complete genome of “*Cand*. Gracilinexa elegans” FG1^T^ (1.45 Mbp, with 1334 predicted genes) and a near-complete genome of *Azonexus* sp. JB1 (99% completeness; 4.7 Mbp, with 4453 predicted genes) (Supplementary Table 1). Metaproteomics analysis of a more advanced enrichment (401-2-F5, Supplementary Fig. 1), in which the two partners together accounted for 88.9% of the community, detected 473 proteins of “*Cand.* Gracilinexa elegans” FG1^T^ (35% of predicted proteins) and 51% of the predicted proteome of *Azonexus* sp. JB1. These datasets provided the basis for linking the observed infection dynamics to the molecular capacities and physiological responses of the two partners.

Phylogenomic analysis placed the CPR bacterium within the class *Cand*. Gracilibacteria of the Patescibacteriota, order BD1-5. The organism shared less than 90% 16S rRNA gene sequence identity with *Cand.* Vampirococcus lugosi and *Cand.* Absconditicoccus praedator of the sister order *Cand*. Absconditabacterales (Supplementary Fig. 4; Supplementary Fig. 5), indicating that it represents a distinct lineage within the *Cand*. Gracilibacteria. We therefore propose the name “*Cand.* Gracilinexa elegans” FG1^T^, referring to small cell size and a host-attached lifestyle with obvious preference for a specific host. To our knowledge, this is the first stable cultivation of a groundwater-derived representative of this lineage, and of a CPR bacterium derived from shallow groundwater.

Continuous cultivation resulted in an enrichment of “*Cand.* Gracilinexa elegans” FG1^T^ to up to 64% of the community after 145 days and to 86.6% after transfer to synthetic groundwater medium containing 100 µM acetate instead of hydrogen as electron donor (Supplementary Fig. 6). Following isolation of *Azonexus sp*. strain JB1 in pure culture, supplementation of host cells at each transfer facilitated reduction of the accompanying community members (Supplementary Fig. 1, 6). Further purification by dilution-to-extinction yielded a defined two-member consortium consisting exclusively of “*Cand.* Gracilinexa elegans” FG1^T^ and *Azonexus sp.* strain JB1. Unless otherwise stated, all subsequent experiments were performed using this defined co-culture.

### Host-associated growth of *Cand*. Gracilinexa elegans

Scanning electron microscopy revealed that “*Cand.* Gracilinexa elegans” FG1^T^ consistently exhibited a host-associated lifestyle, with cells attached to *Azonexus sp.* JB1, forming cell stacks that typically contained two to seven cells but occasionally extended to ∼ 20 cells (Fig. 1A-F). Individual host cells occasionally carried multiple stacks, and in some cases, stacks physically connected two adjacent host cells, pointing to a cell stack-mediated mode of infecting new host cells. Fluorescence microscopy further showed that stacks consist of multiple DNA-containing, membrane-enclosed compartments, suggesting that the whole multicellular structure may be viable (Fig. 1G-H, Supplementary Fig. 7).

**Figure 1:**
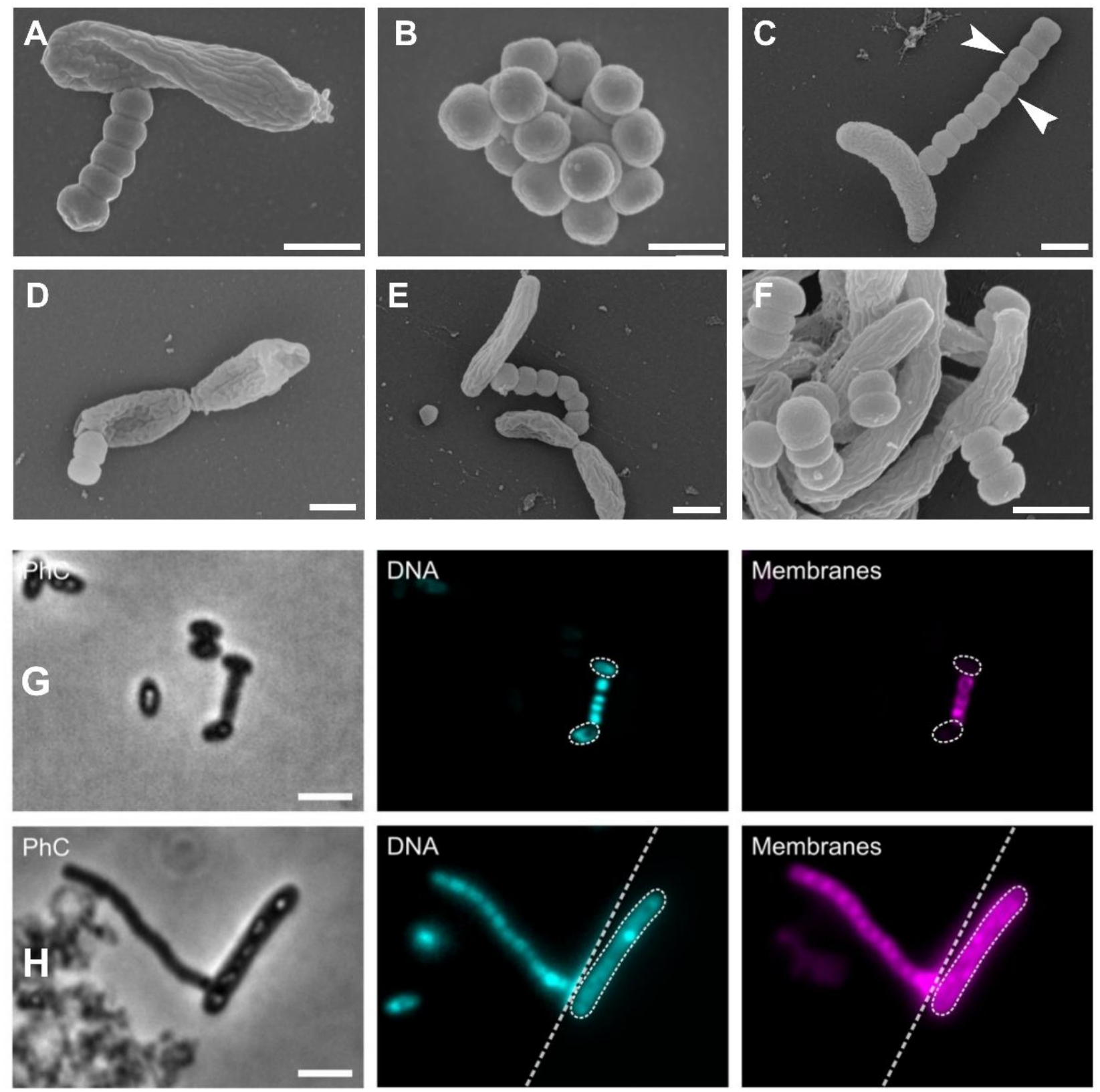
Scanning electron images of “*Cand*. Gracilinexa elegans” FG1^T^ and its host *Azonexus* sp. JB1 (A-F) and staining of DNA and membranes with fluorescent dyes (G-H). (A) Stack of five cells of “*Cand*. Gracilinexa elegans” FG1^T^ attached to a host cell. (B) Multiple infections on one host cell. (C) Stack of seven cells of “*Cand*. Gracilinexa elegans” FG1^T^. Cells within a stack displayed clear morphological differentiation along the host-to-apex axis. More distant cells are extended in length and appear slightly segmented (white arrow head). (D) Dividing host cells with one infected daughter cell. (E) Cell stack connecting two different host cells. (F) Cell aggregate with multiple infections. Scale bars represent 500 nm. G-H: Staining of cells with DAPI (DNA), CellBrite® Fix 488 (G, Membranes) and SynaptoRed^TM^ C2 (H, Membranes). Positions of infected host cells are indicated by dashed outlines. Staining behavior of host and “*Cand*. Gracilinexa elegans” FG1^T^ in panel H differed tremendously, therefore brightness and contrast were adjusted differently for the respective regions of the image. Original images are shown in Supplementary Fig. 7. The straight, dashed line separates these regions. Scale bars are 2 µm. PhC = phase contrast.

Cells within a stack displayed clear morphological differentiation along the host-to-apex axis. Cells closest to the host were typically disc-shaped and condensed, with an average diameter of 0.33 ± 0.05 µm and a length of 0.23 ± 0.05 µm, whereas the apical cell was larger and more round-shaped, with a comparable diameter of 0.35 ± 0.04 µm but an increased length of 0.30 ± 0.05 µm (n=11; Mann-Whitney test, p = 0.0056). In addition, barrel-shaped cells with indents in the middle were frequently observed in the more distal part of the stack (Fig. 1C).

### Host-attached cell division drives unidirectional cell stack extension

To follow the formation of the host-associated cell stacks of “*Cand*. Gracilinexa elegans” FG1^T^, we investigated the mode of stack growth and cell division using time-lapse microscopy and fluorescence-based tracking of peptidoglycan incorporation. Time-resolved imaging revealed that cell division occurred exclusively in the cell directly attached to the host (Supplementary Fig. 8; Movie 1). Division of this basal cell resulted in the formation of two equally sized daughter cells (*n*-th division) with the proximal daughter cell remaining the basal cell, which would continue to divide in the same manner (*n+1*-th and following divisions, Fig. 1A, C). The distal daughter cell created in the *n+1*-th division would thus displace the distal daughter cell of the *n*-th division away from the host surface, thereby extending the cell stack in a single direction from the host surface.

To resolve spatial patterns of cell wall synthesis during stack extension, we tracked the incorporation of fluorescently labeled D-alanine (HADA) over 24 hours. Strong signals likely resulting from constriction during division and signals entirely outlining cells were consistently detected in proximal stack regions while fainter signals pointing towards cell elongation were observed throughout the remaining stack (Fig. 2A, B). Such signal distribution is consistent with only the basal cell dividing while displacing the distal daughter cells of earlier divisions away from the host.

**Figure 2:**
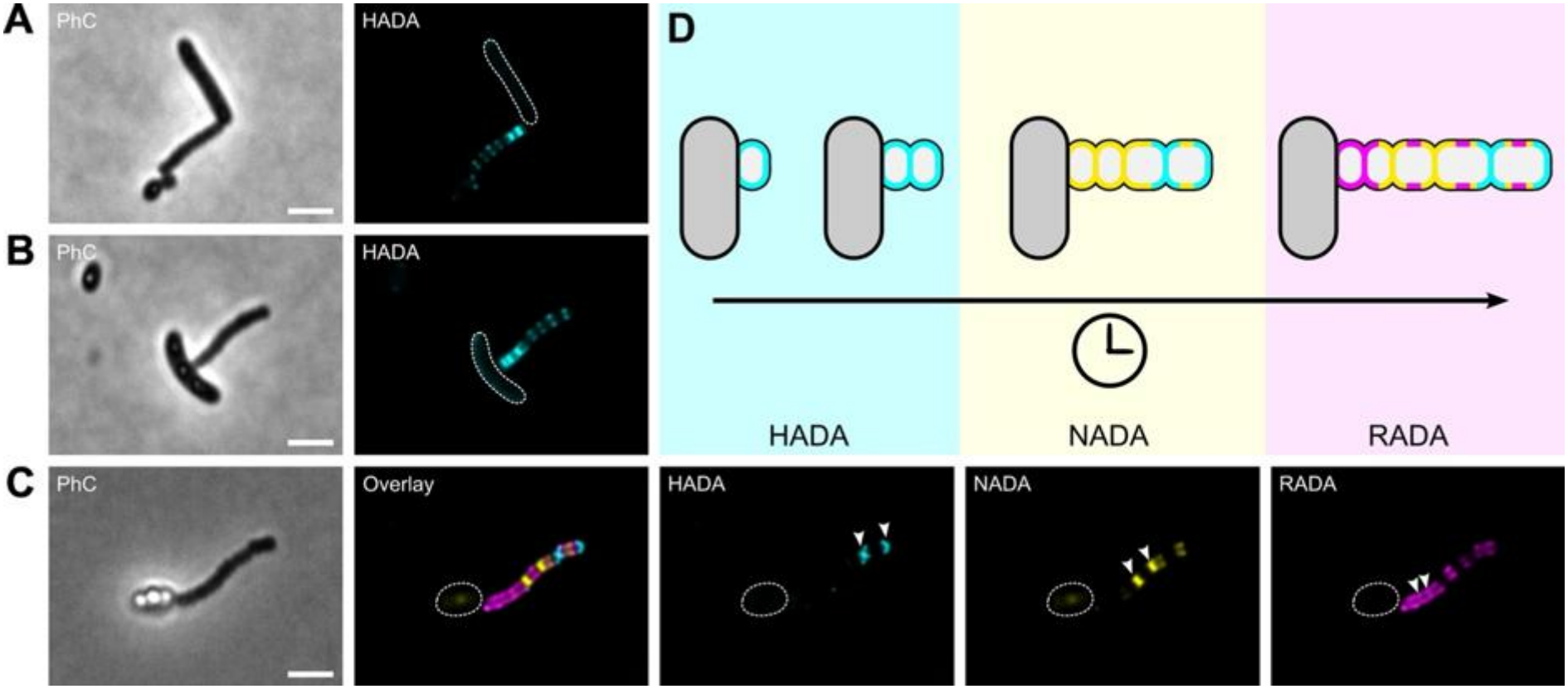
Tracking peptidoglycan incorporation in cell stacks of “*Cand*. Gracilinexa elegans” FG1^T^ using fluorescently labeled D-alanine (HADA, NADA, RADA). (A, B) Incorporation of HADA for 24 hours shows strong signals consistent with septum formation indicating that division events of “*Cand*. Gracilinexa elegans” FG1^T^ happen close to the host cell. Weaker signals toward the stack apex indicate sites of peptidoglycan incorporation due to cell elongation. (C) Sequential application of HADA, NADA and RADA for 11/11/7 hour intervals. Signals of the fluorophore applied first (HADA) are only visible in the apical region of the cell stack, while the most recently applied fluorophore (RADA) can mostly be found close to the host cell. Majority of HADA and NADA signals relate to previous division events (white arrowheads), while RADA signals represent both septum formation (white arrowheads) and cell elongation. Positions of infected host cells are indicated by dashed outlines. Scale bars are 2 µm. PhC = phase contrast. (D) Schematic model of integration of the three different fluorophores during stack growth of “*Cand*. Gracilinexa elegans” FG1^T^.

To improve temporal resolution of cell wall synthesis, sequential pulse-chase experiments with D-alanine labeled with three different fluorophores (HADA, NADA and RADA in this order) were performed. Signals from the first pulse (HADA) were detected in the apical regions of the stack, followed by NADA signals around the middle and in the apical regions of the stack, while RADA signals were found throughout the stack (Fig. 2C). Notably, signals of HADA (applied first) and NADA (applied second) almost only seemed to be result of division events during the first 22 h of the experiment. Only few, very faint NADA signals consistent with cell elongation were present, while RADA signals spanned across the stack only excluding regions with HADA and NADA signals attributed to division events. These observations indicate that peptidoglycan septae built into the sacculus during constriction do not undergo remodelling later on, while peptidoglycan in mid-cell is constantly remodelled due to cell elongation in older cells (Fig. 2D), explaining also the different cell lengths throughout the stacks observed in SEM.

### Cell stack-mediated transmission enables infection of new host cells

To directly resolve the mechanism by which “*Cand.* Gracilinexa elegans” FG1^T^ infects new host cells, we performed time-resolved microscopy over 17 hours using a microfluidics system under anoxic conditions. These observations revealed that host-attached cell stacks directly mediate transmission to new host cells. As motile, non-infected *Azonexus* cells passed infected host cells, the apical cell of a stack occasionally established contact with a new host cell, forming a transient bridge between the two host cells. In multiple independent events, the apical cell remained connected to both the original stack and the new host cell for at least 10 minutes, before detaching from the original stack while remaining attached to the new host cell. Subsequent cell division of “*Cand*. Gracilinexa elegans” FG1^T^ on the newly infected host cell led to the formation of a new cell stack, typically within a few hours after initial attachment.

Importantly, sequential transfer events were observed in which additional cells from the original stack were transferred, one after another to host cells. During this process, the apical cell could also be transferred to already infected host cells, indicating that the apical cell is not capable of differentiating between not infected and already infected host cells. The original stack continued to elongate through division of its basal, host-attached cell, enabling repeated transmission from a single host-associated structure.

Notably, infection was initiated exclusively by the apical cell and never by intermediate cells within the stack, indicating that infection competence is unipolar. Following infection, the infectious pole becomes the host-attachment site while the opposite pole - generated by the preceding division - acquires infection competence. On the cell stack of the old host, the distal pole of the new apical cell - exposed by the transmission event - acquires infection competence (Fig. 3B). Additionally, we did not detect successful transmission by detached stacks or free-floating cells of “*Cand*. Gracilinexa elegans” FG1^T^. Together, these observations characterize a polarity maturation cycle in which infection competence is acquired by the apical pole, consumed as that pole becomes the host-attachment site, and regenerated at the newly exposed apical pole of the stack.

**Figure 3:**
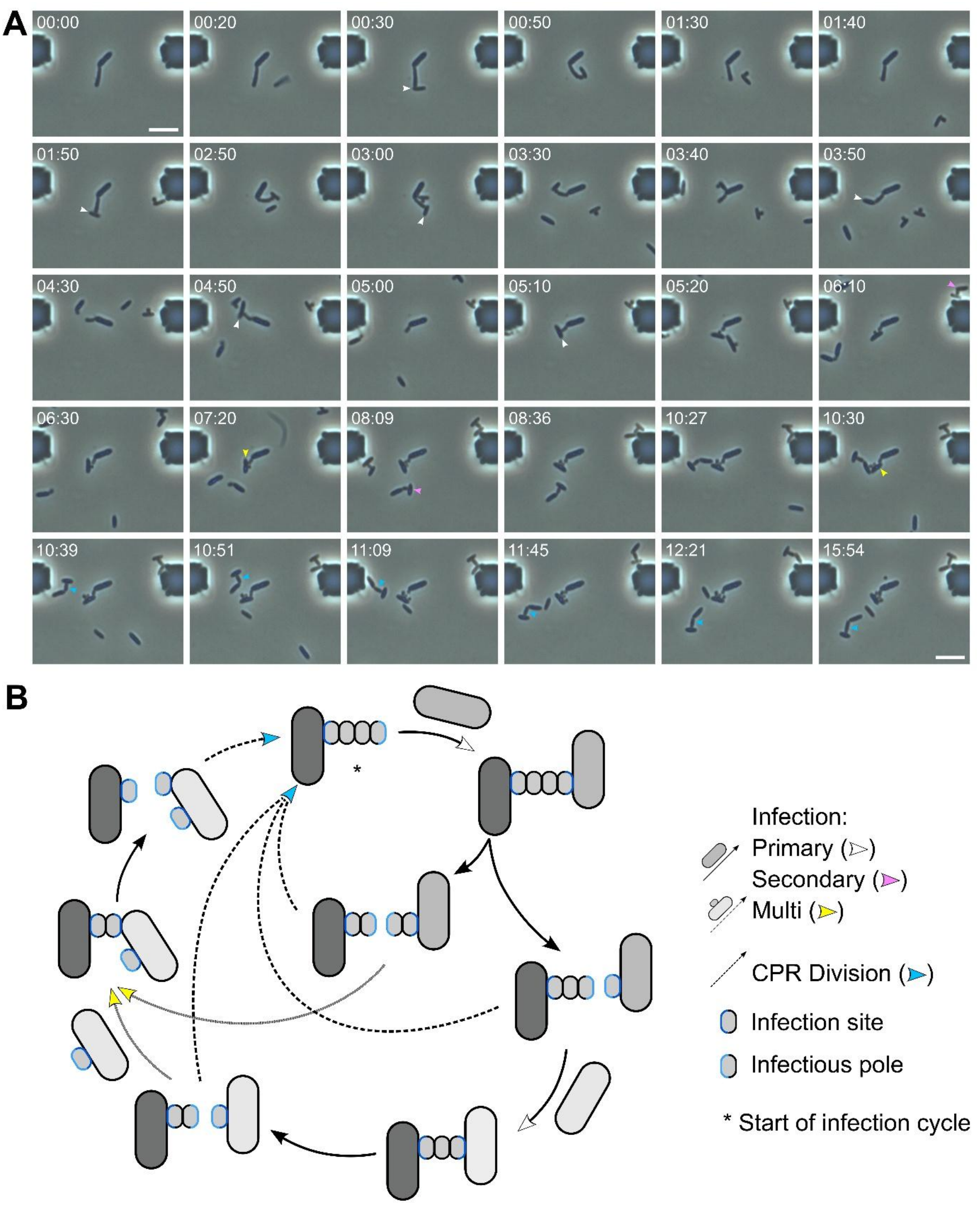
Transmission of “*Cand*. Gracilinexa elegans” FG1^T^ from host to host. (A) Time-lapse of “*Cand.* Gracilinexa elegans” FG1^T^ cell division and cell transmission inside an anaerobic microfluidic device (selection of images from Suppl. Movie 2. Scale bars represent 2 μm, time format is in hh:mm.). Infected host cells bearing large cell stacks remained immobilized due to their size, while uninfected host cells moved freely within the chamber. Transmission events started by the attachment of the apical cell of a “*Cand*. Gracilinexa elegans” FG1^T^ cell stack to a host cell (white arrowhead). After varying time, the apical cell of the stack was abscided from its origin stack, therefore completing one transmission event (primary infection, white arrowhead). The basal cell on the newly infected host cell divided, resulting in stack extension (blue arrowheads over time). Eventually the apical cell of the stack attached to a new host cell, abscission completed another transmission event (secondary infection, pink arrowhead). Cell division replenished the number of cells per stack (blue arrowheads over time). During the transmission process, apical cells of “*Cand*. Gracilinexa elegans” FG1^T^ did not differentiate between uninfected and infected host cells, giving rise to multi-infected host cells (yellow arrowhead). (B) Conceptual model of the life and infection cycle of “*Cand*. Gracilinexa elegans” FG1^T^ based on the observed transmission and cell division events above. Once attached to a host, the proximal pole of the basal cell of a stack connects the basal cell with the host (infection site, dark blue pole). The distal pole of the apical cell of the stack is ready for infection (light blue pole) and transforms into an infection site upon attachment, the infection potential of the stack is regenerated at the distal pole of the apical cell.

To assess the effects of infection on host cell integrity, we employed life/dead-staining based on SYTO 9 and propidium iodide. Despite extensive colonization by “*Cand.* Gracilinexa elegans” FG1^T^, most infected host cells observed in life/dead-staining maintained membrane integrity (Fig. 4). Even host cells bearing long cell stacks frequently showed strong signals corresponding to intact cell membranes. However, a subset of infected host cells showed compromised membrane integrity (Supplementary Fig. 9), suggesting heterogeneous host responses or progressive membrane damage during infection. The presence of compromised membranes and inconclusive DNA staining behavior (indicating absence or very little amounts of DNA present inside the host) matches the proteomic evidence for reduced DNA repair and lipopolysaccharide biosynthesis.

**Figure 4:**
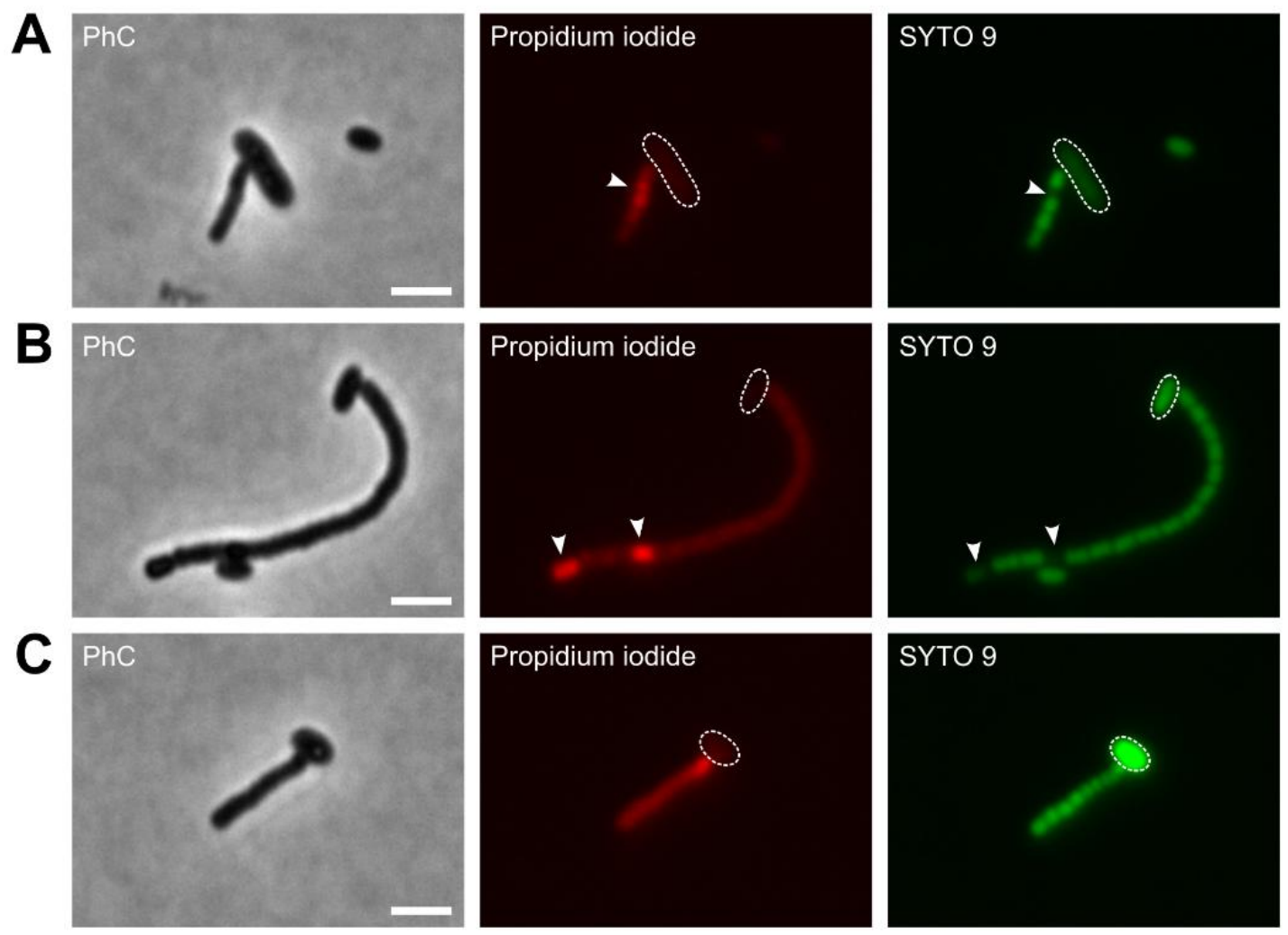
Life-dead staining using propidium iodide (compromised membranes) and SYTO 9 (intact membranes). Majority of infected host cells observed exhibited signals consistent with intact membranes while bearing stacks of various length (A-C, propidium iodide vs SYTO 9). Single “*Cand*. Gracilinexa elegans” FG1^T^ cells within a stack sometimes showed clear signals indicating compromised cell membranes (A, B white arrowheads), while surrounding cells often seemed not affected. Positions of infected host cells are indicated by dashed outlines. Scale bars are 2 µm. PhC = phase contrast.

### Genomic and proteomic analyses reveal molecular basis of host interaction and exploitation

The proteome of *Azonexus* sp. JB1 contained proteins for acetate-fueled growth under nitrate-reducing conditions, including proteins representing the complete denitrification pathway and the TCA cycle (Fig. 5A). In contrast, the detected proteome of “*Cand*. Gracilinexa elegans” FG1^T^ was dominated by functions related to cell-surface interactions and transport (Fig. 5B). Detected proteins included large membrane proteins, type IV pili components, glycosyltransferases, and other proteins previously implicated in cell-cell interactions of CPR bacteria such as hemolysin and hemolysin translocators [11, 12, 13] (Fig. 5B). Genes encoding peptidoglycan hydrolases and the integral membrane protein ComEC were also identified. In addition, “*Cand*. Gracilinexa elegans” FG1^T^ encoded ten fibrinogen-related proteins and several lectin/glucanase and phage-tail chaperone-related proteins, which were consistently detected at the proteome level, potentially contributing to host attachment.

**Figure 5:**
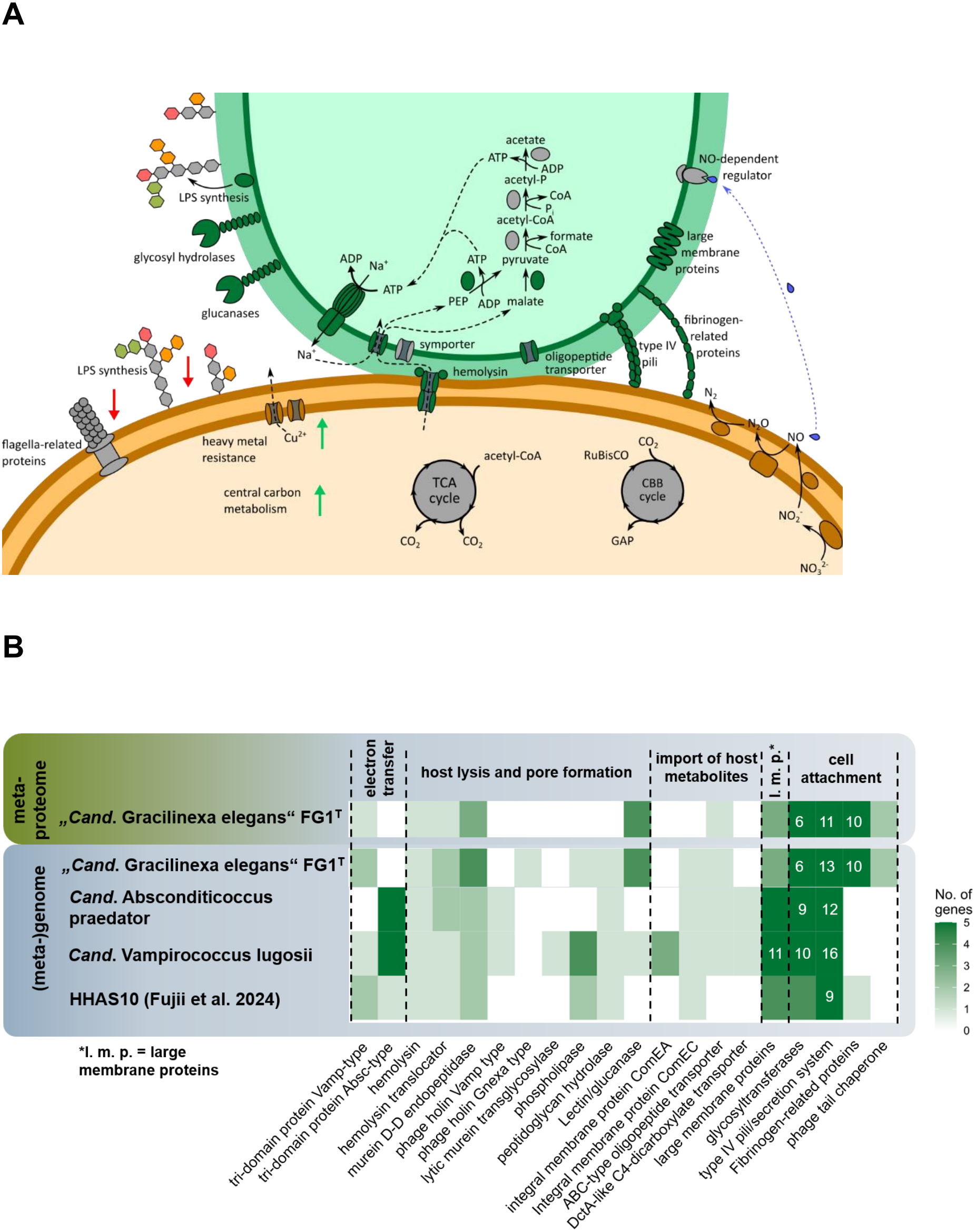
Genomic potential and expressed functions of “*Cand*. Gracilinexa elegans” FG1^T^ and its host *Azonexus* sp. JB1, and comparison across cultivated representatives of *Cand*. Gracilibacteria. (A) Key metabolic capabilities and functions central for host attachment and metabolic exchange. Features associated with “*Cand*. Gracilinexa elegans” FG1^T^ filled with dark green or grey colour denote detection on both the genomic and proteomic level or only on the genomic level, respectively. Green or red arrows depict functions associated with the host *Azonexus* sp. JB1 which exhibited higher or lower expression, respectively, in the co-culture compared to the *Azonexus* monoculture. Culture material for metaproteomics analysis was harvested eight days after the co-culture had been transferred to fresh media. (B) Comparison of the genetic repertoire related to host infection across cultivated representatives of *Cand*. Absconditabacterales or order BD1-5 [12, 13, 63]. Functions expressed on the proteome level are additionally displayed for “*Cand*. Gracilinexa elegans” FG1^T^. Numbers denote those cases where the number of loci encoding a given function exceeded five.

Consistent with its host-dependent lifestyle, “*Cand*. Gracilinexa elegans” FG1^T^ exhibited a highly reduced metabolic repertoire and lacked pathways for the biosynthesis of most amino acids and other essential cellular building blocks (Fig. 5A). Encoded and detected enzymes indicated that ATP was primarily generated via substrate-level phosphorylation, including both pyruvate kinase and an acetate kinase. Numerous transporters, including Na^+^-dependent symport systems and an F-type H^+^/Na^+^-transporting ATPase, were detected or encoded, together with hydrolytic enzymes such as proteases and nucleases that could degrade host-derived macromolecules prior to uptake.

Comparison of the proteome of *Azonexus* sp. JB1 grown in monoculture with that of co-cultures containing infected and uninfected host cells revealed that the presence of “*Cand*. Gracilinexa elegans” FG1^T^ was associated with broad changes in the host proteome, including functions related to carbon metabolism, cellular stress and envelope-associated processes. Several proteins related to heavy-metal resistance were detected specifically in co-culture, together with additional enzymes of central carbon metabolism, including fructose-1,6-bisphosphatase, L-lactate dehydrogenase, glycerol kinase, and aldehyde and acetaldehyde dehydrogenases. Co-cultures were furthermore associated with reduced detection of host proteins involved in phage response, DNA repair, and lipopolysaccharide biosynthesis, and absence of several host flagella-associated proteins (Fig. 5A).

### Growth dynamics reveal tight coupling between parasite proliferation and host metabolic activity and growth

To investigate whether host metabolism influences the growth of “*Cand*. Gracilinexa elegans” FG1^T^, we followed both partners in co-culture by quantitative PCR under autotrophic (H₂/CO₂) and heterotrophic (acetate) growth conditions, using nitrate as electron acceptor (Fig. 6). Under both conditions, growth of “*Cand*. Gracilinexa elegans” FG1^T^ closely followed host population growth without a detectable lag phase (Fig. 6A and B). Minimum generation times of “*Cand*. Gracilinexa elegans” FG1^T^ were similar in autotrophic and heterotrophic co-cultures, reaching 7.0 ± 1.2 h and 6.1 ± 0.7 h, respectively. In both cases, the maximum parasite growth rate coincided with the exponential growth phase of the host population. Growth of *Azonexus* sp. JB1 entered stationary phase at the same stage, irrespective of the presence or absence of “*Cand*. Gracilinexa elegans” FG1^T^, likely due to nutrient limitation (Fig. 6). Notably, cell numbers of “*Cand*. Gracilinexa elegans” FG1^T^ stagnated during the same time in the co-culture, too, indicating the need of an actively dividing host and the inability to proliferate on nutrient-limited host cells or necro-mass only. Infection was widespread under both incubation conditions, with 15 - 52% of host cells infected during growth with H_2_ and 25 - 43% during growth with acetate (Fig. 6E). The ratio of parasite cells to infected host cells was 6.7 ± 6.4 during growth with hydrogen and 13.1 ± 4.6 during growth with acetate, indicating that regardless of autotrophic or heterotrophic growth conditions, the infected host cells supported similar numbers of attached “*Cand*. Gracilinexa elegans” FG1^T^ cells.

**Figure 6:**
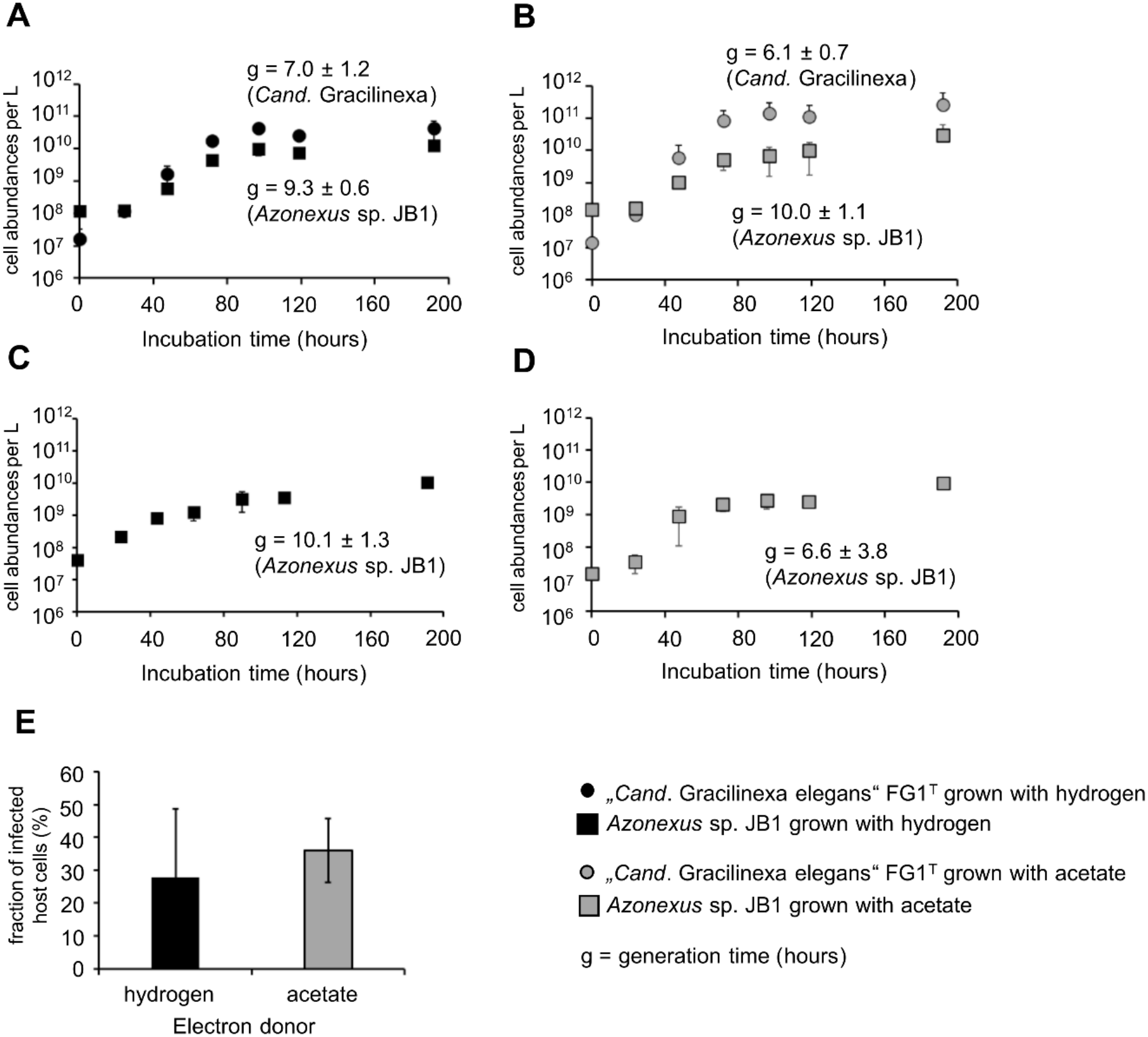
Growth of “*Cand*. Gracilinexa elegans” FG1^T^ and the host *Azonexus* sp. JB1 in co-culture during a 200-hour incubation period with either hydrogen (A) or acetate (B). (C-D) Growth of *Azonexus* sp. JB1 alone with hydrogen (C) or acetate (D). Generation times (g) are displayed and were calculated from the time period of exponential growth. (E) Fraction of infected host cells (%) after 120 hours of incubation, measured in the cultures shown in (A) and (B). Data points (A-D) and bars (E) represent mean and standard deviation of three replicate incubations.

### Nitric oxide availability influences parasite growth and infection dynamics

The tight coupling between host and parasite growth suggested that “*Cand*. Gracilinexa elegans” FG1^T^ responds to signals associated with host metabolism. Since *Azonexus* sp. JB1 may release small amounts of the denitrification intermediate nitric oxide (NO), a common regulator of cell growth in symbiotic or parasitic interactions [18, 19], we hypothesized that NO may likewise act as a signaling molecule in our system when grown under denitrifying conditions.

Addition of the NO scavenger Carboxy-PTIO at concentrations of 10 and 20 µM resulted in reduced “*Cand*. Gracilinexa elegans” FG1^T^ abundances after 5 days of incubation (Fig. 7A, Supplementary Fig. 10), however, without significant differences compared to the untreated control. Generation times of “*Cand*. Gracilinexa elegans” FG1^T^ differed significantly between 0 µM and 20 µM (Dunn’s Posthoc test, p = 0,009208), while 10 µM Carboxy-PTIO primarily seemed to reduce final parasite abundance without measurably affecting maximum growth rates (Fig. 7B). Growth of the host in mono- and co-culture was not affected by Carboxy-PTIO, even at the highest concentration tested (Fig. 7B, C), indicating that the reduced parasite proliferation was not simply caused by impaired host growth.

**Figure 7:**
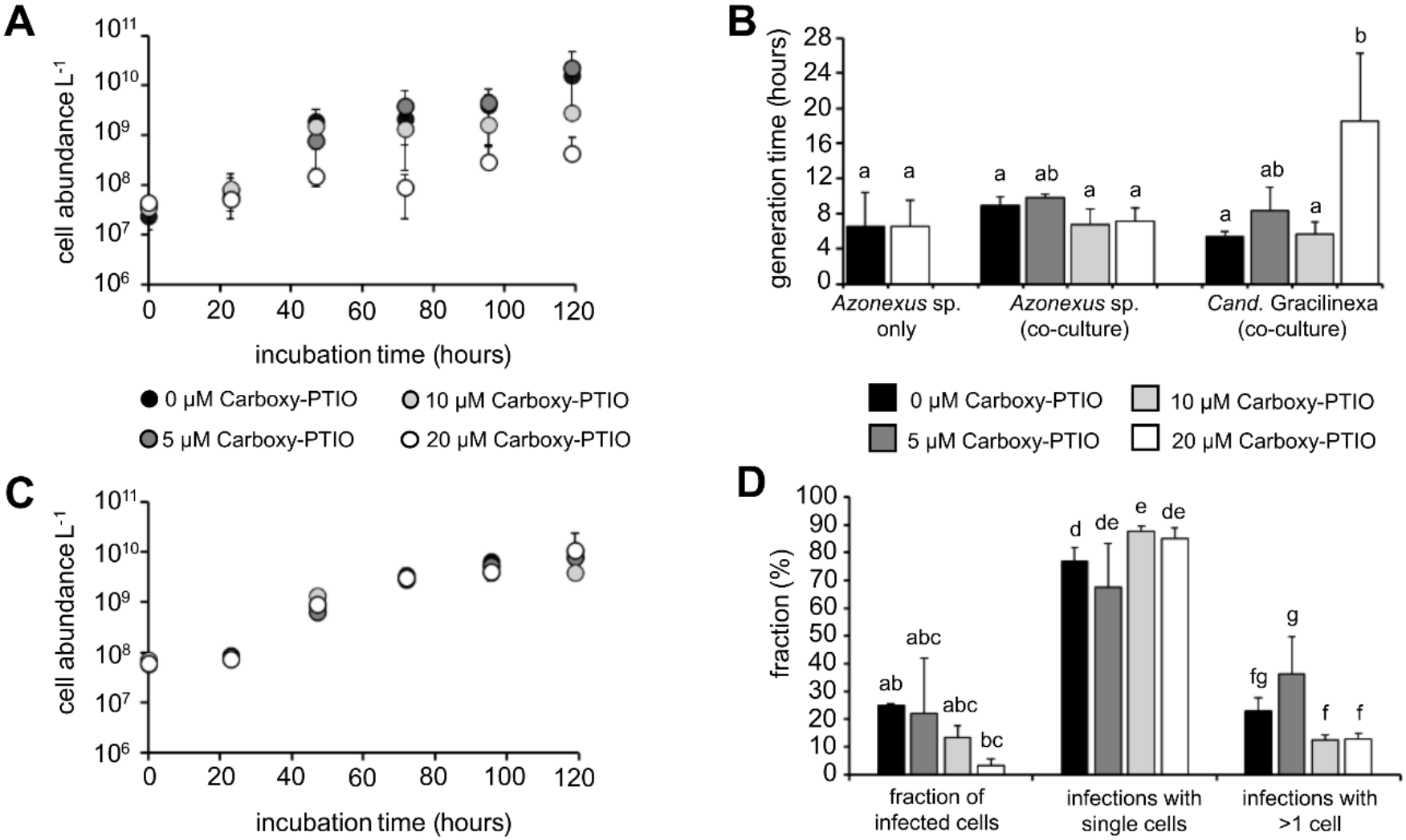
Growth of *Azonexus* sp. JB1 and “*Cand*. Gracilinexa elegans” FG1^T^ in co-culture in the presence of the NO scavenger Carboxy-PTIO at 0 µM (control), 5 µM, 10 µM, and 20 µM. Cultures were grown with 60 µM nitrate and 60 µM acetate. (A+B) Change of estimated cell abundances of “*Cand*. Gracilinexa elegans” FG1^T^ (A) and *Azonexus* sp. JB1 (B) during a 119-hours incubation period. (C) Generation times of *Azonexus* sp. JB1 (grown alone and in co-culture) and “*Cand*. Gracilinexa elegans” FG1^T^. (D) Fraction of infected cells, fraction of host cells with attached cell stacks containing single cell infections with “*Cand*. Gracilinexa elegans” FG1^T^ (among all infected host cells), and fraction of host cells with attached cells stacks containing at least two cells of “*Cand*. Gracilinexa elegans” FG1^T^ (among all infected host cells). Data points (A, C) and bars (B, D) represent mean and standard deviation of three replicate incubations.

Carboxy-PTIO also altered infection dynamics. The overall fraction of infected host cells after five days of incubation decreased significantly with increasing concentration of Carboxy-PTIO (Ordinary Least Squares Regression, p = 0.0129) and was about eight times lower in the presence of 20 µM Carboxy-PTIO than in untreated controls (Fig. 7D). Cell stack lengths also shifted toward shorter stacks (Fig. 7D), pointing towards a reduced number of division events. These observations implicate NO as molecular trigger whose availability promotes cell division of “*Cand*. Gracilinexa elegans” FG1^T^ cells which in turn leads to larger cell stacks and increases the number of infection events. The presence of a putative regulator associated with cell morphogenesis and NO signaling in the genome of “*Cand*. Gracilinexa elegans” FG1^T^ provided additional support for this hypothesis, although its NO specificity and regulatory function require further investigations.

### Occurrence of “*Cand*. Gracilinexa elegans” FG1^T^ in groundwater systems suggests ecological relevance of host-associated propagation

To assess the environmental occurrence of both partners, we analyzed their abundance and the groundwater hydrogeochemistry in the source aquifer. Amplicon-based analysis detected “*Cand.* Gracilinexa elegans” FG1^T^ and *Azonexus sp. JB1* throughout a four-year monitoring period. “*Cand*. Gracilinexa elegans” FG1^T^ typically accounted for less than 0.9% of the community, whereas *Azonexus* sp. JB1 accounted for approximately 0.4 - 16%. During a 16-month period, three transient increases in *Azonexus* sp. JB1 abundance to approximately 3 - 10% coincided with increases in “*Cand*. Gracilinexa elegans” FG1^T^, which reached relative abundances of up to 35% (Supplementary Fig. 11). During these peaks, the parasite-to-host ratio was 2.02 ± 1.92, equaling the ratio observed under laboratory conditions with H₂. Groundwater nitrate concentrations ranging from 2 to 66 µmol L^-1^ over time, in the presence of 0.99 to 2.36 mg L^-1^ oxygen, pointed to conditions under which denitrification could occur, potentially along with enhanced formation of the denitrification intermediate NO in the presence of oxygen [20].

## Discussion

In this study, we established a stable co-culture of a groundwater-derived CPR bacterium and its host. By combining cultivation, time-resolved microscopy, physiological experiments, and omics analyses, our work provides a mechanistic framework linking host physiology, host-sensing, host exploitation, and transmission in this novel CPR-host association. Infection of new host cells by “*Cand*. Gracilinexa elegans” FG1^T^ appeared to occur exclusively via large host-attached cell stacks that enable sequential infection of multiple host cells while maintaining association with the original host. This strategy fundamentally differs from previously described modes of infection by CPR bacteria and provides a mechanism by which host-dependent microorganisms can achieve efficient propagation without a free-living stage.

Transmission in *Cand*. Saccharimonadia, the only CPR bacteria for which host cell infection has been studied in detail so far, relies on the continuous production of free-living progeny that actively seek and attach to new host cells via type IV pili, followed by epibiotic growth [8, 9, 10, 11]. The slower proliferation of “*Cand.* Gracilinexa elegans” FG1^T^ (∼6 hours per generation) is in sharp contrast with the rapid production of free-living progeny in *Cand*. Saccharimonadia (∼23 minutes), likely reflecting a trade-off between high reproductive output, rapid dispersal, and the risk associated with a free-living transmission stage.

Apparently, unidirectional reproduction with cell division restricted to the basal, host-attached cell appears to be a common feature among CPR and DPANN lineages for which the mode of cell division has been described [11, 21]. Unidirectional growth may represent a general consequence of highly host-dependent lifestyles in which growth is concentrated at the interface through which nutrients are acquired. Accordingly, genomic and proteomic analyses revealed a pronounced investment in surface-associated proteins and transport functions such as type IV pili, glycosyltransferases, large membrane proteins, and fibrinogen-related proteins. Similar proteins have previously been implicated in host attachment and cell-cell interactions in other CPR lineages [11, 12, 13]. Together with the highly reduced metabolic repertoire of “*Cand.* Gracilinexa elegans” FG1^T^, these findings support a lifestyle characterized by strong dependence on host-derived metabolites and cellular building blocks, e. g., RNA as major nutrient source, as recently proposed [22].

A striking feature of the interaction between “*Cand.* Gracilinexa elegans” FG1^T^ and its host was the tight coupling between parasite proliferation and host population growth with maximum parasite growth rates coinciding with the host’s exponential growth phase under both autotrophic and heterotrophic conditions. This pattern suggests that “*Cand.* Gracilinexa elegans” FG1^T^ preferentially proliferates when host cells are metabolically active and resources are readily available. Intriguingly, scavenging of NO using Carboxy-PTIO reduced the abundance of “*Cand*. Gracilinexa elegans” FG1^T^, infection frequency, and cell stack extension without measurably affecting host growth. Nitric oxide is a well-established signaling molecule in microbial systems and has been implicated in regulating cellular physiology, stress responses, and interspecies interactions [23, 24]. We propose that “*Cand*. Gracilinexa elegans” FG1^T^ senses low levels of NO leaking from the denitrifying host cells, potentially mediated by a putative NO responsive growth regulator encoded in its genome. This may trigger cell division and stack elongation as NO indicates the metabolic activity of the infected host cell as well as proximity of actively growing uninfected host cells. Its putative function in the context of Patescibacteriota-driven interactions has not been described yet but might be of broader relevance, given that host-associated lifestyles are particularly common in oxygen-deficient subsurface environments where denitrification is a major respiratory process.

A second striking feature of the interaction was that infection did not generally result in rapid host cell lysis. Despite extensive colonization, most infected *Azonexus* cells retained membrane integrity. Additionally, nutrient limitation led to an arrest of abundance increase in host as well as parasite, underscoring the CPR’s need for a host with active metabolism. At the same time, infected cells contributed little to host population growth, suggesting that infection is associated with a substantial reduction in host cell division. The observed mode of interaction bears similarities to the phenomenon of “parasitic castration” in eukaryotic host-parasite systems, in which host reproduction is suppressed while metabolic activity is maintained [25, 26]. The molecular basis of this reduction remains unclear but might involve mechanisms similar to those previously reported for *Cand*. Saccharimonadia. Here, 23% of the most up-regulated host genes in co-culture encoded functions related to general stress response, including regulatory cascades that inhibit host protein biosynthesis [8, 27], while cell division genes were significantly downregulated. Notably, between 65 and 75% of the host population remained uninfected throughout cultivation. Similar population structures have been reported for *Cand*. Saccharimonadia-host systems [28], suggesting that maintenance of a reservoir of uninfected host cells may represent a common feature of CPR-host associations, which supports long-term persistence of the parasite despite reduced proliferation of infected cells.

Host-attached transmission minimizes the risk of transmission failure and may be particularly advantageous in groundwater ecosystems, where encounter rates between cells are often low and energy resources are limited. As successful transfer requires close proximity between hosts, stack-mediated propagation may be favored in spatially structured communities such as biofilms and microbial aggregates. Consistent with this possibility, groundwater representatives of *Cand*. Gracilibacteria have been detected in rock-associated biofilms, suggesting an association with hosts that lead an attached lifestyle [29]. The persistent co-occurrence of “*Cand*. Gracilinexa elegans” FG1^T^ and *Azonexus* sp. JB1 in the source aquifer, including coincident abundance peaks, further underscores the ecological relevance of their association.

### Description of “*Candidatus* Gracilinexales” order nov

(Gra.ci.li.ne.xa.les. N.L. fem. n. *Gracilinexa*, a Candidatus bacterial genus; -ales, ending to denote an order; N. L. fem. pl. n. *Gracilinexales*, the order of the genus *Gracilinexa*). Corresponds to the order-level taxon “BD1-5”. Epibiotic coccoid slender Patescibacteriota within the class “*Cand*. Gracilibacteria”. The known hosts are facultative anaerobic and facultative autotrophic Gammaproteobacteria capable of denitrification.

### Description of “*Candidatus* Gracilinexaceae” fam. nov

(Gra.ci.li.ne.xa.ce’ae. N.L. fem. n. *Gracilinexa*, a Candidatus bacterial genus; -aceae, ending to denote a family; N. L. fem. pl. n. *Gracilinexaceae*, the family of the genus *Gracilinexa*). Epibiotic coccoid slender Patescibacteriota belonging to the order “BD1-5”, proposed to be renamed to “*Cand*. Gracilinexales”, within the class “*Cand*. Gracilibacteria”. The known hosts are facultative anaerobe and facultative autotrophic Gammaproteobacteria capable of denitrification.

### Description of “*Candidatus* Gracilinexa” gen. nov.”

Gracilinexa: (Gra.ci.li.ne.xa L. adj. gracilis, slender; NL. fem. adj. nexa, connected, attached; N.L. fem. Gracilinexa, slender cells with lifestyle attached to a host cell. Coccoid cell shape. Epibiotic lifestyle and obligatory dependence on the host cells. Phylogenetic affiliation with order BD1-5 within the class-level taxon Gracilibacteria, phylum Patescibacteriota according to GTDB taxonomy. Identity of 16S rRNA gene sequences with *Cand*. Vampirococcus lugosii and *Cand*. Absconditicoccus praedator is less than 90%. The type species of the genus is “*Candidatus* Gracilinexa elegans”.

### Description of “*Candidatus* Gracilinexa elegans, sp. nov. (e.le.gans L. n. elegans, being selective, or being graceful)

Description of the species is identical to the genus description. The host is *Azonexus* sp. strain JB1. Average cell diameter is 0.33 ± 0.05 µm and the DNA GC content is 55%. The complete genome sequence has been deposited at NCBI under the bioproject number PRJNA1513806. The type strain is “*Cand*. Gracilinexa elegans” FG1^T^.

## Methods

### Field site and sampling

Groundwater samples for the initial enrichment of “*Cand*. Gracilinexa elegans” FG1^T^ and its host were obtained from the Saale-Elster-Sandsteinplatte Observatory (SESO), located in central Germany near the city of Jena, as part of the CRC 1076 AquaDiva [30]. Groundwater was sampled from well S1 at a depth of 54 m, providing access to groundwater of sandstone-dominated alternations of sand-, silt- and claystones of the Bernburg formation (Lower Buntsandstein, Lower Triassic, Olenekian-Anisian age) that is part of an aquifer complex of regional importance [31]. The groundwater at this well is characterized by low oxygen concentrations (< 2 mg L^-1^), nitrate concentrations ranging from 2 to 66 µmol L^-1^, and a slightly alkaline pH ranging from 7.1 to 8.0. Prior to sampling, groundwater was pumped with a submersible sampling pump (MP1, Grundfos) until stationarity of physicochemical parameters was reached, as previously described [32]. Specific electrical conductivity, pH, water temperature, dissolved oxygen concentration, and redox potential were measured on-site using electrometric methods in a flow-through cell with daily calibrated sensor-systems (WTW and SI Analytics, Xylem Analytics, Germany). Sampling was conducted in four-week intervals (February 2020 to December 2021) or six-week intervals (January 2022 – November 2023) for regular monitoring of groundwater quality and microbial community composition. Groundwater sampled in November 2023 was used to start the enrichment cultures.

### Filtration and chemical analysis

For molecular microbial community analysis of the groundwater, approximately 10 liters were sequentially filtered through 0.2 and 0.1 µm pore size filters (polycarbonate, Nuclepore, Whatman) and stored at -80°C until further processing. For enrichment cultures, between 5 and 10 ml were filtered through 0.1 µm pore size filters (polyethersulfone, Supor, Pall Corporation). In addition, samples for monitoring community shifts and nitrogen compound conversions in the enrichment cultures were prepared by centrifugation of 1 ml subsample at 12,000 x g for 10 min. Supernatants were used for chemical analysis, while cell pellets were stored at -80°C until direct PCR on these cell pellets was performed. Concentration of nitrate and nitrite in the original groundwater and in the enrichment cultures were analyzed using the salicylate method [33] and the method by Griess [34], respectively. Analysis of other hydrochemical groundwater parameters was performed as described elsewhere [32]. Concentrations of hydrogen in the headspace of the enrichment cultures were measured by gas chromatography using a 5890A gas chromatograph (Hewlett Packard).

### Enrichment and culture media

For the initial enrichment, 60 ml of groundwater from well S1 was incubated in 120 ml serum bottles with butyl rubber stoppers at 15°C in the dark under anoxic conditions (enrichment cultures 1.1 to 1.6) (Supplementary Fig. 1). The headspace was flushed with 90% N_2_ and 10% CO_2_ and was then amended with 300 µM sodium nitrate and 5% hydrogen in the headspace. Community composition was first monitored after 70 days of incubation and then in intervals of approx. two weeks for the next four months. Nitrate (100 µM) and hydrogen (5%) were replenished six times during this incubation period. After 31 weeks of incubation, culture material from enrichment cultures 1.1 and 1.2 was transferred to synthetic groundwater medium composed of 0.5 g L^-1^ NaCl, 0.4 g L^-1^ MgCl_2_ x 6 H_2_O, 0.01 g L^-1^ MgSO_4_ x 7 H_2_O, 0.2 g L^-1^ CaCl_2_ x 2 H_2_O, 0.2 g L^-1^, KH_2_PO_4_, 0.25 g L^-1^ KCl, 0.01 g L^-1^ NH_4_Cl, and 2.5 g L^-1^ NaHCO_3_ at pH 7.5 – 7.8, 1 ml L^-1^ vitamin solution (DSMZ, Methanogenium medium 141), 1 ml L^-1^ of trace element solution (DSMZ, SL10), 10 µM of selenite solution, 10 µM of tungstate solution, 100 µM nitrate and 100 µM acetate and cultivated in this medium with continuous transfers. For time-lapse microscopy and later cultivation experiments, the concentration of NaHCO_3_ was reduced to 0.25 g L^-1^, along with a headspace gas composition of 95% N_2_ and 5 % CO_2_.

The host strain *Azonexus* sp. JB1 was isolated by plating a 1:100 dilution of the enrichment culture 1.1 on R2A agar and incubation under microaerophilic conditions for four weeks. The host was maintained in liquid culture, using the synthetic groundwater medium containing 300 µM acetate and 300 µM nitrate. For continuous cultivation of the Gracilibacteria-host consortium, culture material from the host strain was added to the enrichment culture containing “*Cand*. Gracilinexa elegans” FG1^T^ at each transfer at a fraction of 0.001 to 1%.

Further purification of “*Cand*. Gracilinexa elegans” FG1^T^ along with its host was achieved by the dilution-to-extinction method in two 96-well culture plates (see Supplementary Material for more detailed information). Culture material from wells containing “*Cand*. Gracilinexa elegans” FG1^T^ was transferred to serum bottles containing synthetic groundwater medium supplemented with 30 µM acetate and 30 µM nitrate for further cultivation. Purity of the resulting consortia was tested by amplicon sequencing and test cultivation on R2A and LB plates.

### DNA and protein extraction, amplicon sequencing, metagenomic sequencing, and proteomics analysis

DNA extraction from filtered groundwater and enrichment cultures was performed using the DNEasy PowerSoil Pro kit (Qiagen, Hilden, Germany) following the manufacturer’s protocol. Libraries for amplicon sequencing of bacterial 16S rRNA genes from extracted DNA and cell pellets were generated using a two-step protocol with a first PCR using Hotstar Taq Mastermix (Qiagen, Hilden, Germany) and the primer combination Bakt_0341F/Bakt_0785R [35], followed by a second PCR with RubyTaq Mastermix (JenaBioscience, Jena, Germany) to add barcodes for later sequencing on an Illumina MiSeq using v3 chemistry [36]. A library for metagenomic sequencing was prepared from DNA of enrichment culture 1.4 obtained after 70 days of incubation using the NEBNext Ultra II FS library Prep kit for Illumina (New England Biolabs), following the manufacturer’s protocol, with purification using AMPure© XP Beads (Beckman Coulter, Inc.). The final library was sequenced (10 pM final concentration, 5% PhiX) using v2 chemistry on an Illumina MiSeq system in paired-end mode (2×250 bp).

For proteomics analysis, three replicate cultures of the enrichment that had been continuously subcultured in synthetic medium for seven months (401-2-F5-1, Supplementary Fig. 1) were grown in 400 ml synthetic groundwater medium with 60 µM acetate and 60 µM nitrate and harvested after 8 days by filtration through 0.1 µm pore size polyethersulfone filters (Supor, Pall Corporation). In addition, 20 ml of a culture of *Azonexus* sp. JB1 was prepared in the same way to investigate the proteome of the host alone. Filters were stored at -80°C until protein extraction was performed. Proteins were extracted using a phenol/chloroform-based approach as previously described [37]. Extracted proteins were purified by SDS-polyacrylamide gel-electrophoresis, cleaved by tryptic digestion of the 1D gel pieces and prepared for metaproteomics analysis as previously described [37]. Peptides were analyzed on an Orbitrap Exploris™ 480 mass spectrometer (Thermo Fisher Scientific). More details on metaproteomic sample preparation are provided as Supplementary Material.

### Sequence data and proteomics data analysis

Data obtained from 16S rRNA gene targeted amplicon sequencing of groundwater samples and enrichment culture samples were analyzed using the dada2 pipeline [38] in R (R Core team 2020), using the SILVA reference database v138_2 [39] for taxonomic classification. Amplicon Sequence Variants (ASV)-based community composition was combined with results of quantitative PCR to estimate absolute cell abundances, including a correction for multiple 16S rRNA gene operons per taxon based on information provided by the rrndb database [40], following previously published workflows [36].

The quality of the metagenomics sequencing data before and after quality control and trimming was assessed using FASTQC (v.0.11.9) [41]. Sequences were quality controlled and trimmed using BBDUK (v.38.95) [42] (settings: minlen=100 gtrim=rl trimq=20 ktrim=r k=25 mink=11). The trimmed dataset was assembled using metaSPADES (v.3.15.5) [43] with default settings, running only the assembly module. Assemblies were evaluated with QUAST (v.5.2.0) [44]. Automated binning and refinement were done using METAWRAP (v.1.3.2) [45] with its binning and bin refinement modules with thresholds. The former included METABAT2 (v.2.12.1) [46], MAXBIN2 (v.2.2.6) [47] and CONCOCT (v.1.0.0) [48]. For the latter, we applied thresholds of 50% and 5% for completeness and redundancy. Completeness and redundancy were additionally evaluated using CHECKM (v.1.2.2; [49]). The recovered bins were taxonomically classified with GTDBTK (v2.3.0; [50]). For CPR MAGs, a CPR-specific single copy marker gene set was used for estimation of completeness. For annotation of the encoded genes in the MAGs, DRAM (v. 1.4.6; [51]) was used with default settings. For MAGs affiliated with order BD1-5, translation table 25 was used to account for the noncanonical use of the stop codon UGA to encode glycine in this group [52].

For construction of a phylogenomic tree to assess the taxonomic placement of “*Cand*. Gracilinexa elegans” FG1^T^, previously published MAGs of representatives of *Cand*. Gracilibacteria and related groups were obtained, including cultured members of the CPR and MAGs from our previous studies in groundwater systems [29, 53]. Determination of completeness and taxonomic classification of these MAGs was done as described above. Phylogenomic trees based on ribosomal protein genes were constructed using the anvi’o workflow (v.7.1, [54]) with default settings.

Mass spectrometric raw data were processed using Proteome Discoverer software version 2.5 (Thermo Fisher Scientific) with the SequestHT search engine (see Supplementary Material for more information). A sequence database derived from the obtained MAGs of the co-culture was used as reference for protein identification. Proteins were considered detected in a respective sample if at least one unique peptide was identified in this sample.

### Quantitative PCR

For groundwater samples and initial enrichments, bacterial 16S rRNA genes were quantified by quantitative PCR using the primer combination Bac8Fmod/Bac338Rabc [55, 56] and Brilliant II SYBR Green Mastermix (Agilent Technologies) as previously described [57] on a CFX Touch qPCR system (BioRad). For specific and simultaneous monitoring of the growth of *Azonexus* sp. JB1 and “*Cand*. Gracilinexa elegans” FG1^T^, we developed a probe-based qPCR approach with the primer combination Bakt_0341F and Bakt_0785R [35] and probe Gra-1 (FAM-gagtttgtgccggatactggcgaacta–BMN-Q1) and probe Azo-1 (Cyanine5-ctctttcagccgggaagaaatcacatgg-BMN-Q2) and cycling conditions of 10 minutes at 95°C, followed by 45 cycles of 1 minute at 95°C, 1 minute at 55°C, and 1 minute at 72°C, using Brilliant qPCR probe mix (Agilent Technologies). PCR reactions contained 12.5 µL Mastermix, 1.25 µL BSA (0.25 mg L^-1^), 0.4 mM of each primer and 0.2 mM of each probe, and 5 µL undiluted culture material. Standard curves were linear from 250 to 2.5 x 10^8^ genes per reaction. Specificity and accuracy of the assays were assessed by comparison with absolute abundances estimated from amplicon sequencing and SYBR Green-based qPCR, as well as direct cell counts of *Azonexus* sp. JB1.

### Light microscopy and scanning electron microscopy (SEM)

Light microscopic observation and imaging for regular monitoring of the culture was performed after staining cells with 1% carbolfuchsin and mounting on agarose-coated slides, using an Axioplan fluorescence microscope (Carl-Zeiss, Jena, Germany) and a POLARIS camera with GRYPHAX software version 2.1.0.724 (Jenoptik, Jena, Germany).

For sample preparation for scanning electron microscopy, 5 ml of culture material was concentrated by centrifugation at 10,000 x g for 10 minutes, followed by resuspension in 300 µl 0.1M cacodylate buffer containing 4% glutaraldehyde. The resuspended culture material was then spotted on poly-lysin-coated microscopic carrier slides and left overnight to settle and attach. Carrier slides with attached cells were then washed with cacodylate buffer and dehydrated with ethanol in serially increased concentrations for 15 min each (30%, 50%, 70%, 80%, 90%, 100%). Dehydration was followed by critical point drying in a Leica EM CPD300 Automated Critical Point Dryer (Leica, Wetzlar, Germany). Samples were then sputter coated with gold, aiming for a layer thickness of 30 nm in a BAL-TEC SCD005 Sputter Coater (BAL-TEC, Liechtenstein). Samples were analyzed at different magnifications with a Zeiss (LEO) 1530 Gemini field emission scanning electron microscope (Carl Zeiss GmbH, Oberkochen, Germany) at 7kV acceleration voltage and a working distance of 5 nm using an InLens secondary electron detector.

### Assessment of growth and infection spread

To compare growth of “*Cand*. Gracilinexa elegans” FG1^T^ in association with either autotrophic or heterotrophic growth of the host, incubations were set up in 60 ml synthetic groundwater medium with a headspace of 95% N_2_ and 5 % CO_2_, and 60 µM sodium nitrate. Triplicate incubations were prepared for each condition, supplemented with either 5% hydrogen in the headspace (autotrophic growth) or 60 µM sodium acetate (heterotrophic growth). Incubations were inoculated from culture line P1C8 (Supplementary Fig. 1) and amended with 0.08% culture material from the *Azonexus* JB1 pure culture, based on the total culture volume. Cultures were incubated at 15°C in the dark without agitation and monitored for cell growth by qPCR approximately every 24 hours for five days. Subsamples were taken from the same serum bottle over time for each triplicate. Changes in estimated cell abundances over time were used to calculate generation times. On day five, additional subsamples were taken for light microscopy, and 50 random images were taken from each incubation. Infected and non-infected cells were manually counted to assess the overall fraction of infected cells under the different incubation conditions.

### Incubation experiment in the presence of the NO scavenger Carboxy-PTIO

Incubation experiments with the NO scavenger Carboxy-PTIO [20] were conducted on co-cultures grown in 60 ml synthetic groundwater medium supplemented with 60 µM acetate and 60 µM nitrate, using triplicates for each treatment. Growth of the host alone was compared between control settings (0 mg/L Carboxy-PTIO) and 70 µM Carboxy-PTIO. The *Azonexus* sp. – “*Cand*. Gracilinexa elegans” FG1^T^ co-culture was grown in the absence of Carboxy-PTIO (control) or in the presence of Carboxy-PTIO at concentrations of 5 µM, 10 µM, and 20 µM, respectively. Growth was monitored by qPCR in 24-hour intervals, and subsamples were taken from the same serum bottle over time for each triplicate. Fraction of infected host cells and cell stack length was assessed by light microscopy after 119 hours of incubation.

### Fluorescence microscopy

To identify sites of peptidoglycan synthesis and rebuilding along the “*Cand*. Gracilinexa elegans” FG1^T^ cell stacks and the host cells, cultures of the culture line P1C8 (Supplementary Fig. 1) were treated with fluorescently-labeled D-alanine (HADA) at a concentration of 0.25 mM 24 hours prior to microscopic observation. In a second approach, the fluorescently labeled D-alanine was applied as a sequence of three differently labeled versions (HADA, NADA and RADA, 0.25 mM) in 11 hours intervals with a seven-hour incubation for the last labeled compound. Prior to applying the next version of the fluorescently labeled D-alanine, cells were washed three times by centrifugation for 5 minutes at 7000 x g and resuspension in synthetic medium. Culture material of culture line P1C8 was additionally subjected to live-dead staining using the LIVE/DEAD BacLight Bacterial Viability Kit (Invitrogen^TM^,Cat. Nr. L7012) and was stained with SynaptoRed^TM^ C2 (Biotium, 12 ng/mL final concentration, 30 min) or CellBrite® Fix 488 (Biotium, 1:1000 dilution, 15 min) and DAPI (3 µg/mL final concentration, 30/15 min respectively) to visualize membranes and DNA. Cells were immobilised on 1% (w/v) agarose pads [58] prepared with synthetic groundwater medium. Imaging was performed with a Nikon Eclipse Ti2 inverted microscope equipped with a Hamamatsu ORCA-Flash4.0LT camera and a Nikon CFI Plan Apochromat Lambda 100X Ph3 oil immersion objective (numerical aperture 1.45) and the software NIS Elements AR software (Version 5.42.03 Build 1812) [59]. More information about settings for fluorescence microscopy is provided as Supplementary Material. Imaging was performed at 19 °C, fluorescence images were recorded as z-stacks with a z-step of 200 nm. Fluorescence images of all experiments except life/dead-staining and staining with SynaptoRed C2/DAPI were processed using Huygens Professional (Version 25.10). Brightness and contrast were adjusted by eye using FIJI (ImageJ2 version 2.14.0) [60].

### Time lapse microscopy to follow growth and infection by “*Cand*. Gracilinexa elegans” FG1^T^

To investigate growth and cell division in real-time, time lapse microscopy was performed with cells of culture line P1C8 (Supplementary Fig. 1). Preparation of samples was essentially performed as described before [61], but under anaerobic conditions in an anaerobic tent filled with forming gas. Briefly, an 18 x 18 mm agarose pad consisting of 1% (w/v) agarose in synthetic groundwater medium with acetate and nitrate was placed on an 18 x 18 mm cover slip. 5 µL of culture material was mounted, left to dry on this pad, and sealed. The sealed mount was then transferred to a Nikon Eclipse Ti2 inverse microscope equipped with a fully-enclosed temperature-adjustable housing. The sample was placed inside a slide holder being part of the motorized stage of the Nikon Ti2, sealed from above by a stage-top incubator connected to constant N_2_ gas flow to allow live imaging under anoxic conditions. For imaging, a Nikon CFI Plan Apochromat Lambda 100X Ph3 oil immersion objective (numerical aperture 1.45) was used and images were captured using a Nikon DS-Ri2 camera. Obtained images were split according to their xy position in the NIS Elements AR software (Version 5.42.03 Build 1812) of the microscope.

To follow infection processes in real-time, cultures of culture line P1C8 had been grown in the presence of hydrogen for 7 days, followed by a transfer to acetate-containing medium for two days, prior to the time lapse experiment. To ensure a constant flow of nutrients while maintaining the possibility of uninfected host to move by CPR stacks, we used a microfluidic platform (CellASIC Onix, Merck) installed in the same microscope as described above and operated under constant N_2_ flow. In addition to the co-culture, cells from a host culture were flushed into the system. For more details on time lapse microscopy, see Supplementary Material.

## Statistical analysis

Tests for differences in cell length of “*Cand*. Gracilinexa elegans” FG1^T^ were performed using Mann-Whitney U test with significance being accepted at p < 0.05. Differences between generation times were tested using Kruskal-Wallis test, followed by Dunn’s Posthoc test. The relationship between the fraction of infected host cells and concentration of the NO scavenger Carboxy-PTIO was assessed by Ordinary Least Squares Regression. All statistical analyses were performed using the software PAST [62].

## Supporting information

Supplementary_Material_Herrmann_et_al

## Declaration of generative AI and AI-assisted technologies in the manuscript preparation process

During the preparation of this work, the authors used ChatGPT to improve the language of the manuscript. The authors reviewed and edited the output as needed and take the full responsibility for the content of the published article.

## Data availability

Amplicon sequencing data of bacterial 16S rRNA genes generated in this study was submitted to the European Nucleotide Sequence Archive with project number PRJEB123826 (for details, see Supplementary Table 2). Metagenomics raw data and genomes of the isolated organisms have been deposited at NCBI under BioProject PRJNA1513806. The mass spectrometry proteomics data have been deposited to the ProteomeXchange Consortium via the PRIDE [64] partner repository with the dataset identifier PXD083291.

## Acknowledgement

The authors thank Falko Gutmann, Stefan Riedel, and René Maskos for excellent technical assistance with groundwater processing, nucleic acid extraction, library preparation for amplicon and metagenomics sequencing, and MiSeq machine operation. Heiko Minkmar is acknowledged for groundwater sampling. We thank Susanne Linde for excellent technical support with sample preparation for scanning electron microscopy and microscopic analysis. Madeleine Kündgen is acknowledged for support during the establishment of the anaerobic time lapse system. This study was funded by the Deutsche Forschungsgemeinschaft under Germany’s Excellence Strategy – EXC 2051 – Project-ID 390713860, and the Collaborative Research Center 1076 AquaDiva, project number 218627073. TH is funded by the Landesgraduiertenstipendium of the Free State of Thuringia awarded by the Friedrich Schiller University Jena. CEWu is funded by the Studienstiftung des deutschen Volkes. TH and CEWu acknowledge support from the Jena School for Microbial Communication (JSMC) that is third-party funded by the Thuringian Ministry of Education, Science and Culture (TMBWK). Climate chambers to conduct experiments under controlled temperature conditions and the infrastructure for high-throughput sequencing were financially supported by the Thüringer Ministerium für Wirtschaft, Wissenschaft und Digitale Gesellschaft (TMWWDG; project B 715-09075 and project 2016 FGI 0024 “BIODIV”). We thank the Microverse Imaging Center for providing support for data analysis. The license for Huygens was funded by the Deutsche Forschungsgemeinschaft (DFG, German Research Foundation) - 460889961. The Microverse Imaging Center is funded by the DFG under Germany´s Excellence Strategy – EXC 2051 – Project-ID 390713860. This work was supported by the Cloud within the German Network for Bioinformatics Infrastructure (de.NBI) and ELIXIR-DE (Forschungszentrum Jülich and W--001, W--004, W--008, W--010, W--013, W--014, W--016, W--022).

## Author contributions

MH, JB and KK designed this study. MH and JB optimized cultivation conditions and enriched and maintained the co-culture of “*Cand*. Gracilinexa elegans” and *Azonexus* sp. JB1. MH and JB performed most of the molecular work and light microscopy. CEWu, TH, and CJ performed fluorescence microscopic approaches and (microfluidic-based) time lapse microscopy. MT and CEWe analyzed the metagenomic data, and MT and NJ performed proteomics work and data analysis. MW performed scanning electron microscopy. KUT and RL provided the field infrastructure for groundwater sampling and physicochemical data of the groundwater. MH and KK wrote the manuscript with contributions from all other authors.

