## Supplementary_Material_Herrmann_et_al for "Host-attached cell stacks mediate sequential host-to-host transmission in a CPR bacterium"

martina.herrmann@uni-jena.de

kirsten.kuesel@uni-jena.de

### Supplementary Methods

#### Establishment of the co-culture by dilution-to-extinction

Further purification of “*Cand*. Gracilinexa elegans” $FG1^T$ along with its host was achieved by the dilution-to-extinction method in two 96-well culture plates. Wells contained 200 µL of synthetic groundwater medium with 30 µM nitrate and 30 µM acetate. Culture material from the enrichment and from *Azonexus* sp. JB1 was diluted in synthetic groundwater medium and used for inoculation of the well plate at an intended final density of two cells of “*Cand.* Gracilinexa elegans” $FG1^T$ and two cells of *Azonexus* sp. JB1 per well. Culture plates were immediately transferred to an air-tight incubation chamber flushed with 90% $N_2$ and 10% $CO_2$ and the gas phase was adjusted every second day with oxygen concentrations occasionally increasing up to 3% during the whole incubation period. Cultures were checked by light microscopy and qPCR after four weeks of incubation and culture material from wells containing “*Cand.* Gracilinexa elegans” $FG1^T$ was transferred to serum bottles containing synthetic groundwater medium supplemented with 30 µM acetate and 30 µM nitrate for further cultivation.

#### Metaproteomics analysis

Proteins were extracted using a phenol/chloroform-based approach as previously described (Taubert et al. 2018). Extracted proteins were purified by SDS-polyacrylamide gel-electrophoresis, cleaved by tryptic digestion of the 1D gel pieces and prepared for metaproteomics analysis as previously described (Taubert et al. 2018). For each nanoLC-MS/MS measurement, 1 µg of peptide lysate was injected into a Vanquish Neo nanoHPLC system (Thermo Fisher Scientific). Peptides were first loaded onto a C18 reversed-phase trapping column (Acclaim PepMap™ 100, 75 µm × 2 cm, 3 µm particle size, nanoViper, Thermo Fisher Scientific) and subsequently separated on a C18 reversed-phase analytical column (Double nanoViper™ PepMap™ Neo, 75 µm × 150 mm, 2 µm particle size, Thermo Fisher

Scientific). Chromatographic separation was performed using mobile phase A, consisting of 0.01% formic acid in $H_2O$, and mobile phase B, consisting of 80% acetonitrile in $H_2O$ with 0.01% formic acid. Peptides were eluted using a two-step gradient at a constant flow rate of 300 nL/min. In the first step, mobile phase B was increased from 4% to 30% over 95 min. In the second step, mobile phase B was increased from 30% to 55% over 40 min. Eluting peptides were ionized using a Nanospray Flex™ Ion Source (Thermo Fisher Scientific) and analyzed on an Orbitrap Exploris™ 480 mass spectrometer (Thermo Fisher Scientific). MS1 spectra were acquired over a scan range of 350–1,550 m/z at a resolution of 120,000. The automatic gain control target was set to $3 \times 10^6$ charges, and the maximum injection time was set to 100 ms. An intensity threshold of 8,000 ions and a dynamic exclusion time of 20 s were applied. The ten most intense precursor ions were selected for MS/MS fragmentation. MS2 spectra were acquired with an isolation window of 1.4 m/z, a resolution of 15,000, an automatic gain control target of $2 \times 10^5$ ions, and a maximum injection time of 100 ms.

Mass spectrometric raw data were processed using Proteome Discoverer software version 2.5 (Thermo Fisher Scientific) with the SequestHT search engine. Database searches were performed with full tryptic enzyme specificity, allowing a maximum of two missed cleavages. The precursor mass tolerance was set to 10 ppm, and the fragment mass tolerance was set to 0.02 Da. Carbamidomethylation of cysteine residues was specified as a fixed modification. Peptide-spectrum matches were further evaluated using the INFERYS rescoring approach, and false discovery rates were controlled at 1% using Percolator. A sequence database derived from the obtained MAGs of the co-culture was used as reference for protein identification. Proteins were considered detected in a respective sample if at least one unique peptide was identified in this sample.

#### Fluorescence microscopy

To identify sites of peptidoglycan synthesis and rebuilding along the “*Cand.* Gracilinexa elegans” $FG1^T$ cell stacks and the host cells, cultures of the culture line P1C8 (Supplementary

Fig. 1) were inoculated to an initial cell density of approx. $1 \times 10^8$ cells per L of “*Cand.* Gracilinexa elegans” $FG1^T$ and $0.5 \times 10^8$ cells per L of *Azonexus* sp. JB1 in synthetic groundwater medium with 30 µM acetate and 30 µM nitrate, and the resulting cultures were incubated for seven days, resulting in a cell density of approx. $5 \times 10^{10}$ cells per liter of “*Cand.* Gracilinexa elegans” $FG1^T$. Incubations were treated with fluorescently-labeled D-alanine (HADA) at a concentration of 0.25 mM 24 hours prior to microscopic observation. In a second approach, the fluorescently labeled D-alanine was applied as a sequence of three differently labeled versions (HADA, NADA and RADA, 0.25 mM) in 11 hours intervals with a seven-hour incubation for the last labeled compound. Prior to applying the next version of the fluorescently labeled D-alanine, cells were washed three times by centrifugation for 5 minutes at 7000 x g and resuspension in synthetic medium. Culture material of culture line P1C8 was additionally subjected to live-dead staining using the LIVE/DEAD BacLight Bacterial Viability Kit (Invitrogen™,Cat. Nr. L7012) and was stained with SynaptoRed™ C2 (Biotium, 12 ng/mL final concentration, 30 min) or CellBrite® Fix 488 (Biotium, 1:1000 dilution, 15 min) and DAPI (3 µg/mL final concentration, 30/15 min respectively) to visualize membranes and DNA. All staining experiments and subsequent treatments were conducted in an anaerobic tent filled with forming gas. Cells were washed three times in synthetic medium with centrifugation for 5 minutes at 7000 x g. Cells were mounted as described before (Wurzbacher et al. 2024). Briefly, cells were immobilised on 1% (w/v) agarose pads prepared with synthetic groundwater medium. Samples were sealed with VLAP (33% (w/w) vaseline (petrolatum), 33% (w/w) lanoline, 33% (w/w) paraffin) to reduce evaporation. Imaging was performed using a set-up described before (Haufschild et al. 2024). Briefly, the set-up consisted of a Nikon Eclipse Ti2 inverted microscope equipped with a Hamamatsu ORCA- Flash4.0LT camera and a Nikon CFI Plan Apochromat Lambda 100X Ph3 oil immersion objective (numerical aperture 1.45) and the software NIS Elements AR software (Version 5.42.03 Build 1812). A SpectraX light source was used for excitation of the fluorophores. HADA signals of the 24 hours incubation experiment were recorded with a DAPI-1160B (Semrock) filter set, pulse-chase images of HADA, NADA, and RADA were imaged using Semrock 395/25 470/24 and 550/15 (CWL/BW) excitation filters, a Semrock FF409/493/573/652-Di02 dicroic beamsplitter and a Semrock FF01-432/515/595/730 quad-band emission filter. The same filter set was used for cells stained with CellBrite Fix 488 and DAPI. Life/dead-staining images were obtained using a FITC-3540C (Semrock) filter set for SYTO 9 and a Texas Red Longpass (Chroma, 19006 AT) filter set for propidium iodide. The same Texas Red Longpass filterset was used to image Synaptored C2, while DAPI signals in this experiment were imaged using a DAPI-1160B (Semrock) filter set. Imaging was performed at 19 °C, fluorescence images were recorded as z-stacks with a z-step of 200 nm. Fluorescence images of all experiments except life/dead-staining and staining with SynaptoRed C2/DAPI were processed using Huygens Professional (Version 25.10). For pulse-chase images, crosstalk correction was applied first. Bleach correction using automatic bleaching detection was applied to all fluorescence images processed in Huygens before deconvolution employing a calculated point-spread-function and using automatic parameters. Brightness and contrast were adjusted by eye using FIJI (ImageJ2 version 2.14.0) (Schindelin et al. 2012).

#### Time lapse microscopy to follow growth and infection by “*Cand*. Gracilinexa elegans” $FG1^T$

To investigate growth and cell division in real-time, time lapse microscopy was performed with cells of culture line P1C8 (Supplementary Fig. 1). Preparation of samples was essentially performed as described before (Kündgen et al. 2025), but under anaerobic conditions in an anaerobic tent filled with forming gas. Briefly, an 18 x 18 mm agarose pad consisting of 1% (w/v) agarose in synthetic groundwater medium with acetate and nitrate was placed on an 18 x 18 mm cover slip. 5 µL of culture material was mounted, left to dry on this pad, and sealed. The sealed mount was then transferred to a Nikon Eclipse Ti2 inverse microscope equipped with a fully-enclosed temperature-adjustable housing. The sample was placed inside a slide holder being part of the motorized stage of the Nikon Ti2, sealed from above by a stage-top incubator connected to constant $N_2$ gas flow to allow live imaging under anoxic conditions. For imaging, a Nikon CFI Plan Apochromat Lambda 100X Ph3 oil immersion objective (numerical aperture 1.45) was used, and images were captured using a Nikon DS-Ri2 camera. Obtained images were split according to their xy position in the NIS Elements AR software (Version 5.42.03 Build 1812) of the microscope.

To follow infection processes in real-time, cultures of culture line P1C8 were grown in the presence of hydrogen for 7 days, followed by a transfer to acetate-containing medium for two days, prior to the time lapse experiment. To ensure a constant flow of nutrients while maintaining the possibility of uninfected host to move by CPR stacks, we used a microfluidic platform (CellASIC Onix, Merck) installed in the same microscope as described above and operated under constant $N_2$ flow to ensure anoxic conditions throughout the incubation. One Onix plate (CellASIC ONIX plate for bacteria cells, 4 chambers) was primed with medium to remove residual PBS from storage. A custom loading sequence flushed in host infected by the CPR (density of $1 \times 10^{11}$ cells per L) from cell inlet 8 and inlet 1 (which also removed all infected host cells only loosely trapped in the system). This step was repeated multiple times until multiple fields of view had sufficient hosts infected with “*Cand*. Gracilinexa elegans” $FG1^T$ cells present. Then, uninfected host was flushed in from inlet 2 to 5 (host cells at a density of $1 \times 10^{10}$ cells per L) with a constant flow of 1 psi. As uninfected hosts were able to move freely in the system, z-stacks were acquired over time for approximately 17 hours at 19°C in the dark. Images were taken at every 10 minutes for 8 hours, then images were acquired every 3 min for additional 9 hours. Images and movies were compiled as described above.

### Supplementary Figures

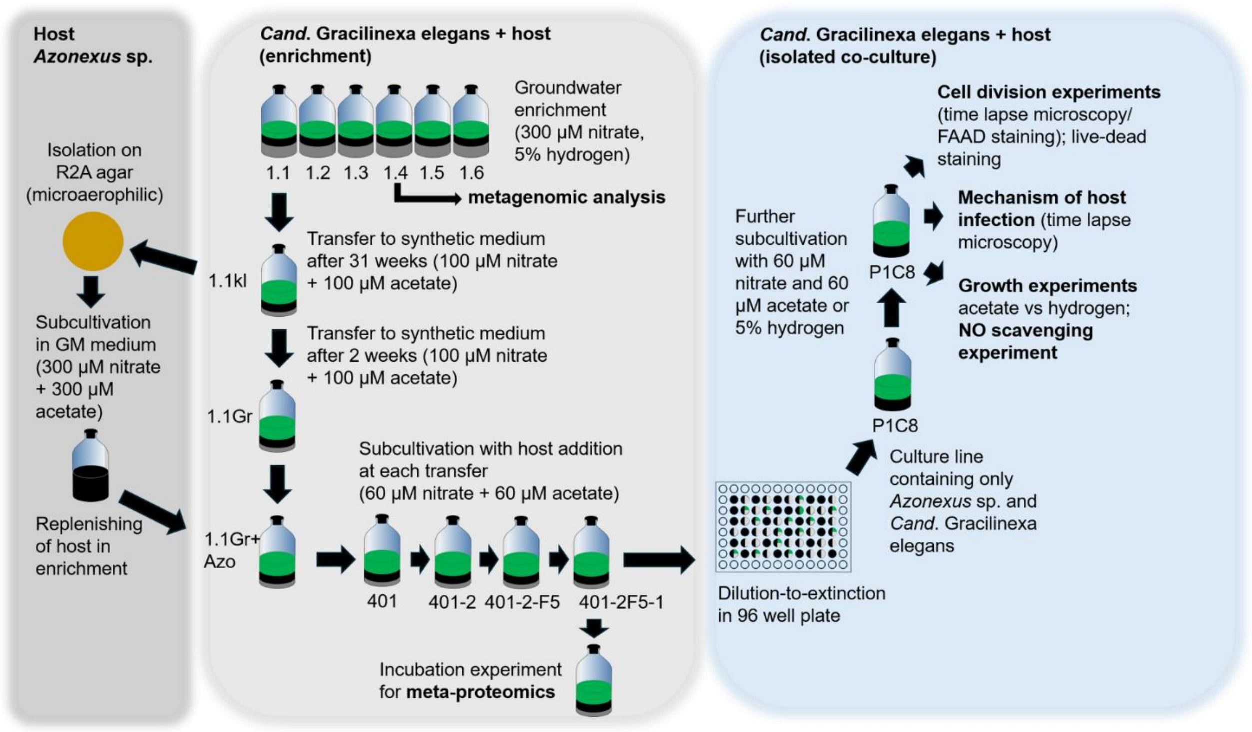


**Supplementary Figure 1:** Overview of enrichment and isolation strategy of the “*Cand*. Gracilinexa elegans” $FG1^T$ - *Azonexus* sp. consortium, and further steps of sub-cultivation. Except for metagenomics and meta-proteomics analysis, all the experiments described in this study were carried out using the isolated co-culture line P1C8.

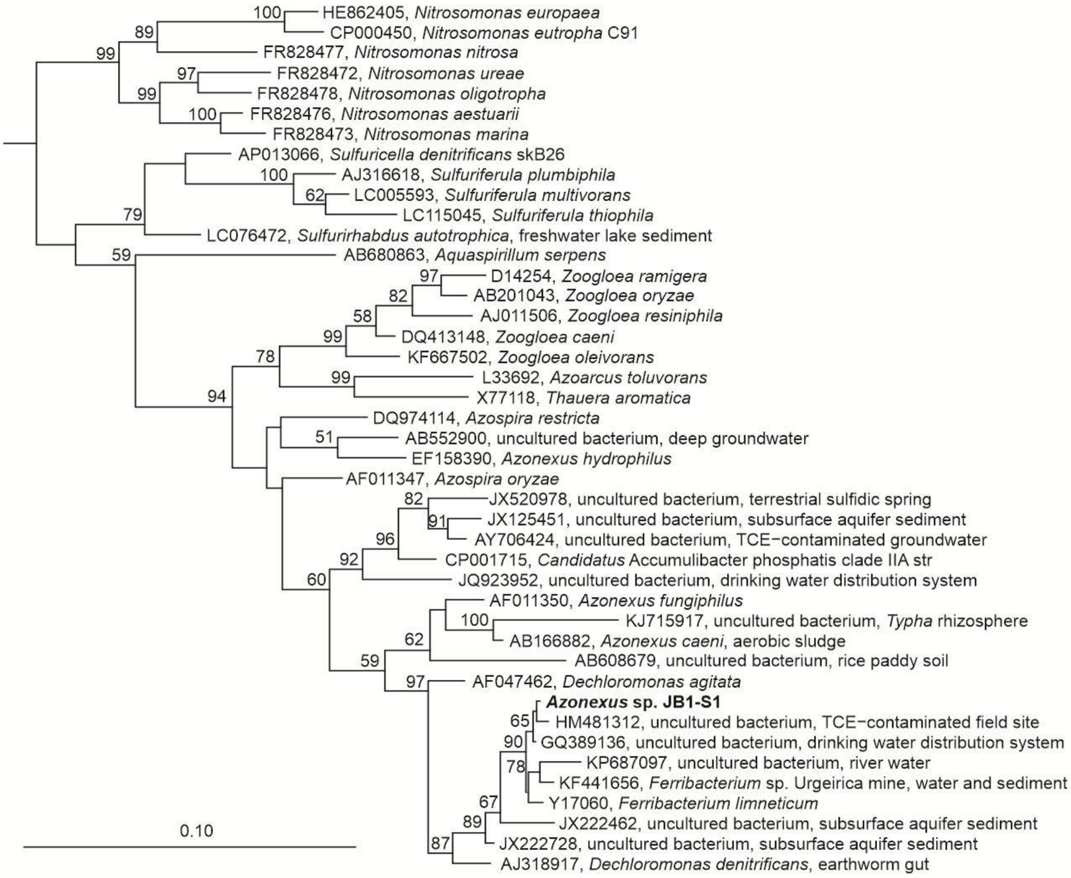


**Supplementary Figure 2:** 16S rRNA gene based phylogenetic tree of *Burkholderiales*, showing the phylogenetic affiliation of *Azonexus* sp. strain JB1. Maximum likelihood tree with 1000 bootstraps. Branches supported by more than 50% of repeated calculations are indicated by numbers. The 16S rRNA gene sequence of *Nitrospira moscoviensis* was used as outgroup.

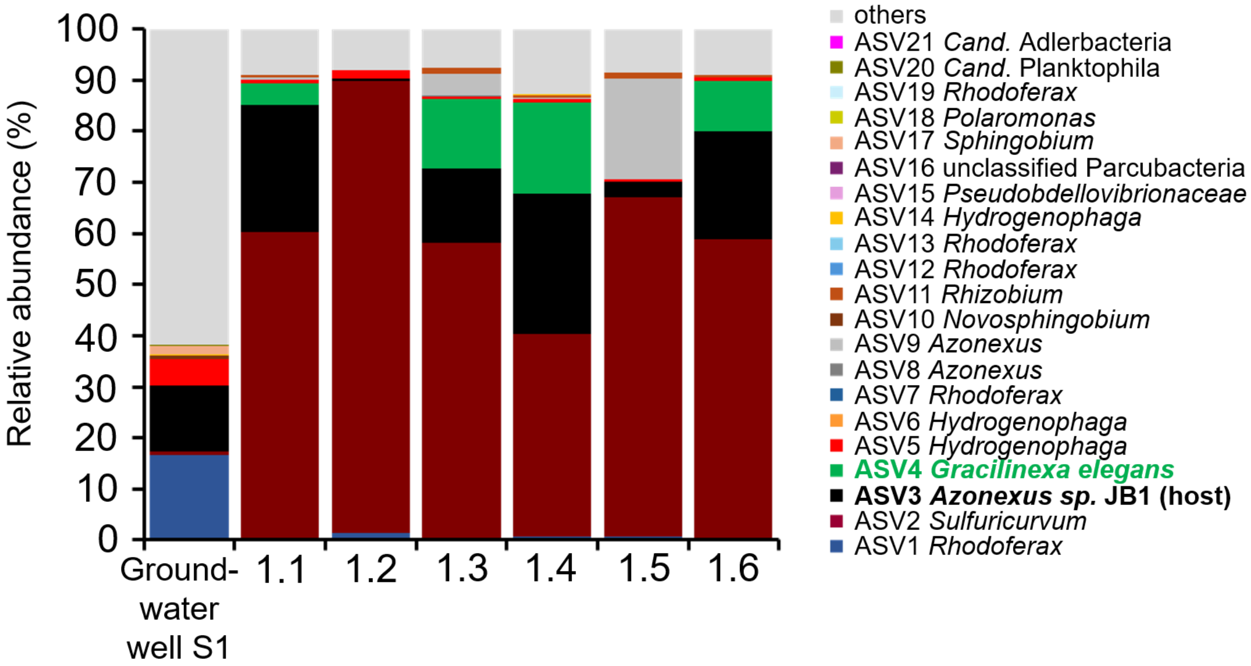


**Supplementary Figure 3:** Occurrence of “*Cand*. Gracilinexa elegans” $FG1^T$ and its host *Azonexus* sp. JB1 in nitrate-reducing enrichments from groundwater after 70 days of incubation, based on 16S rRNA gene targeted amplicon sequencing. Data were corrected for the occurrence of multiple 16S rRNA gene operons per cell. The first bar represents the community composition in the original groundwater used to start the enrichment. Cultures 1.1 to 1.6 represent replicate cultures set up under the same conditions. ASV3 and ASV4 represent the host *Azonexus* sp. JB1 and “*Cand*. Gracilinexa elegans” $FG1^T$, respectively.

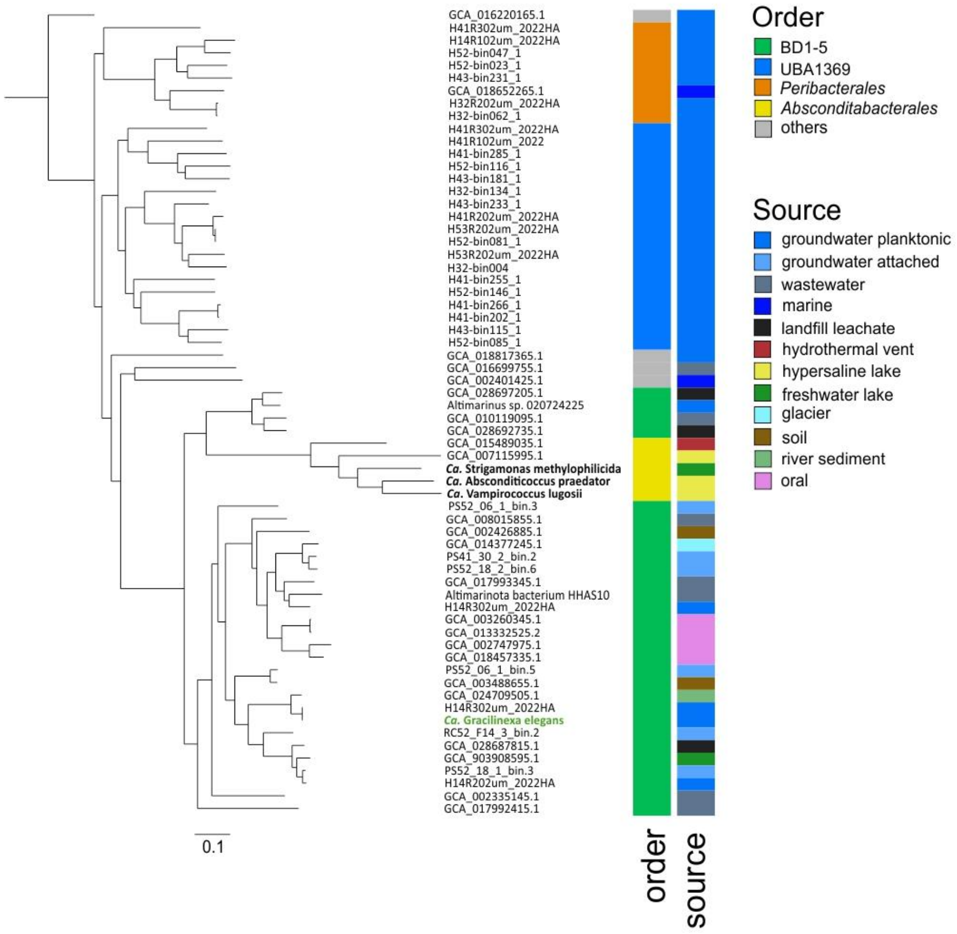


**Supplementary Figure 4:** Phylogenomic placement of “*Cand*. Gracilinexa elegans” $FG1^T$ and other representatives of the class *Cand*. Gracilibacteria. Metagenome-assembled genomes included in the tree as references are derived from NCBI (GCA*). Further MAGs from groundwater included are derived from Overholt et al. 2022, Perez-Carrascal et al. 2025 (H*), as well as Sharma et al. 2026 (PS*, RC*). Published cultivated taxa are shown in bold. Order-level taxonomic affiliation and origin of the respective sequences are indicated by colour. Scale bar denotes 10 different positions per 100 nucleotides.

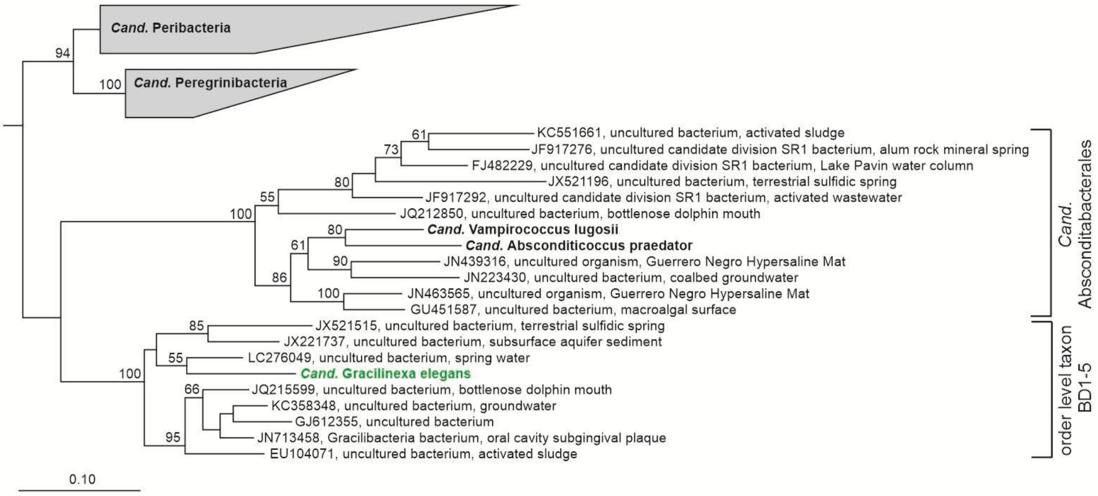


**Supplementary Figure 5:** 16S rRNA gene based phylogenetic tree of the class *Cand*. Gracilibacteria according to SILVA reference taxonomy v138.2, showing the phylogenetic affiliation of “*Cand*. Gracilinexa elegans” $FG1^T$. Maximum likelihood tree with 1000 bootstraps. Support of branches by more than 50% of repeated calculations is indicated by numbers. Phylogenetic placement of *Cand*. Vampirococcus lugosii and *Cand*. Absconditicoccus praedator with the order *Cand*. Absconditabacterales is highlighted in bold.

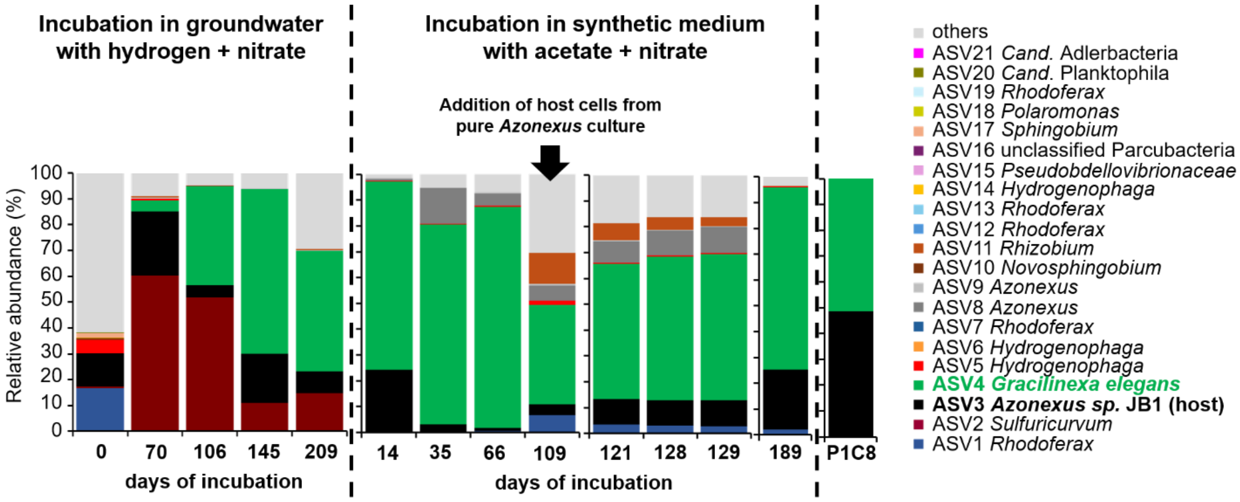


**Supplementary Figure 6:** Enrichment of “*Cand*. Gracilinexa elegans” FG1$^T$ along with its host *Azonexus* sp. JB1 over the total of a 408-days period. Major changes in incubation conditions are indicated. Please note that after the switch from incubation in groundwater to incubation in synthetic medium, the counting of incubation days started with zero again. Culture P1C8 was obtained after dilution-to-extinction. Results are based on 16S rRNA gene targeted amplicon sequencing, and data were corrected for the occurrence of multiple 16S rRNA gene operons per cell. ASV3 and ASV4 represent the host *Azonexus* sp. JB1 and “*Cand*. Gracilinexa elegans” FG1$^T$, respectively.

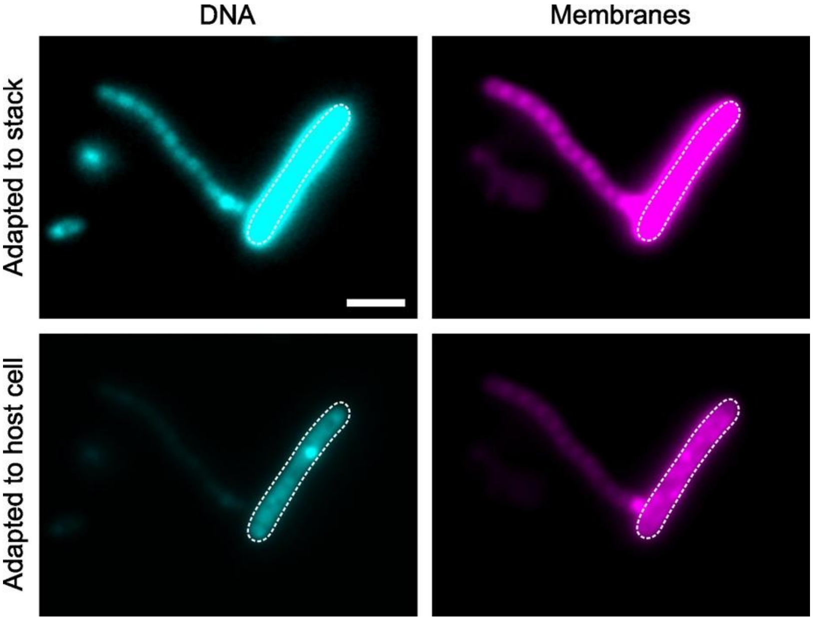


**Supplementary Figure 7:** Full fluorescence images of Figure 2H. Cells were stained with DAPI (DNA) and SynaptoRedTM C2 (Membranes). Positions of infected host cells are indicated by dashed outlines. As staining behavior of host and “*Cand*. Gracilinexa elegans” $FG1^T$ (stack) differed tremendously, brightness and contrast were adjusted differently to display the respective signals appropriately. In Figure 2H, the differently adjusted fluorescence images were combined into a single image with a straight, dashed line separating the differently adjusted regions. The scale bar is 2 µm.

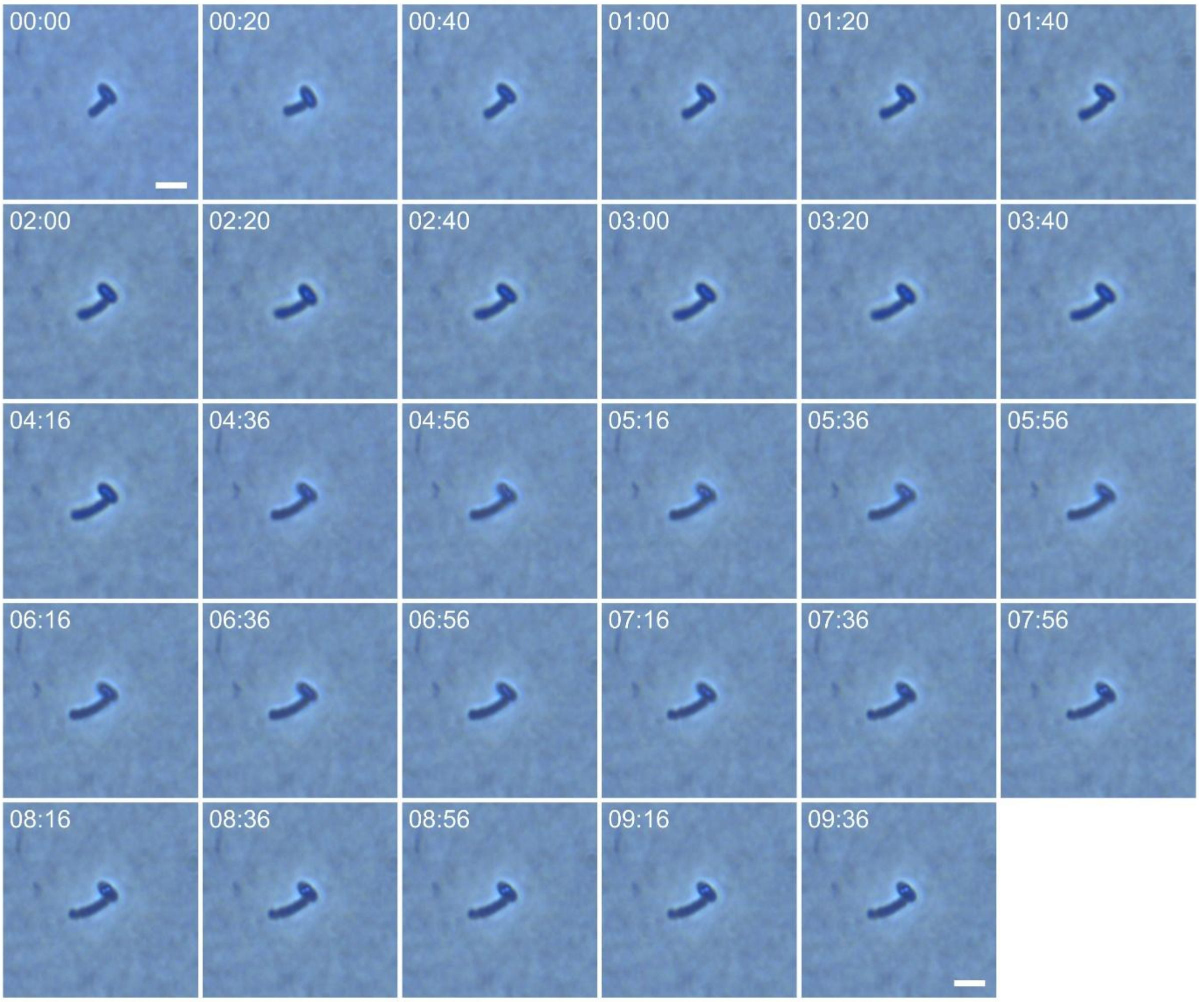


**Supplementary Figure 8:** Extension of a host-attached cell stack of “*Cand*. Gracilinexa elegans” $FG1^T$. The morphology of distal cells remains unchanged, whereas proximal cells undergo slight morphological alterations, indicating that peptidoglycan incorporation and daughter cell formation are restricted to the proximal region of the stack. Scale bar represents 2 µm. The image sequence is shown in Movie 1.

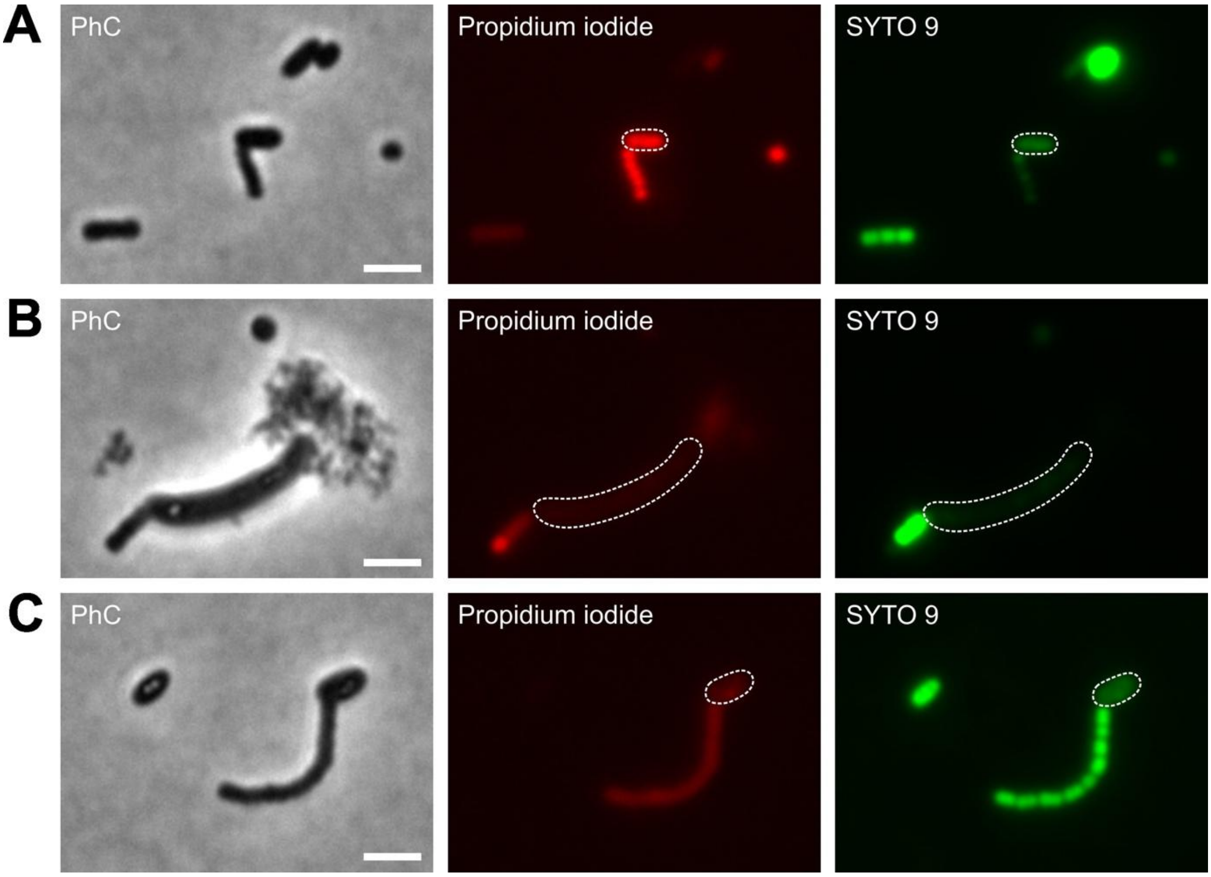


**Supplementary Figure 9:** Life-dead staining using propidium iodide (compromised membranes) and SYTO 9 (intact membranes). The host cell exhibiting the strongest propidium iodide signal was connected to a stack, whose membranes also seemed compromised (A). While most infected host cells exhibited signals consistent with intact membranes, inconclusive staining behavior of a fraction of cells indicated notable heterogeneity in hosts’ responses to infection (B, C). Positions of infected host cells are indicated by dashed outlines. Scale bars are 2 µm. PhC = phase contrast.

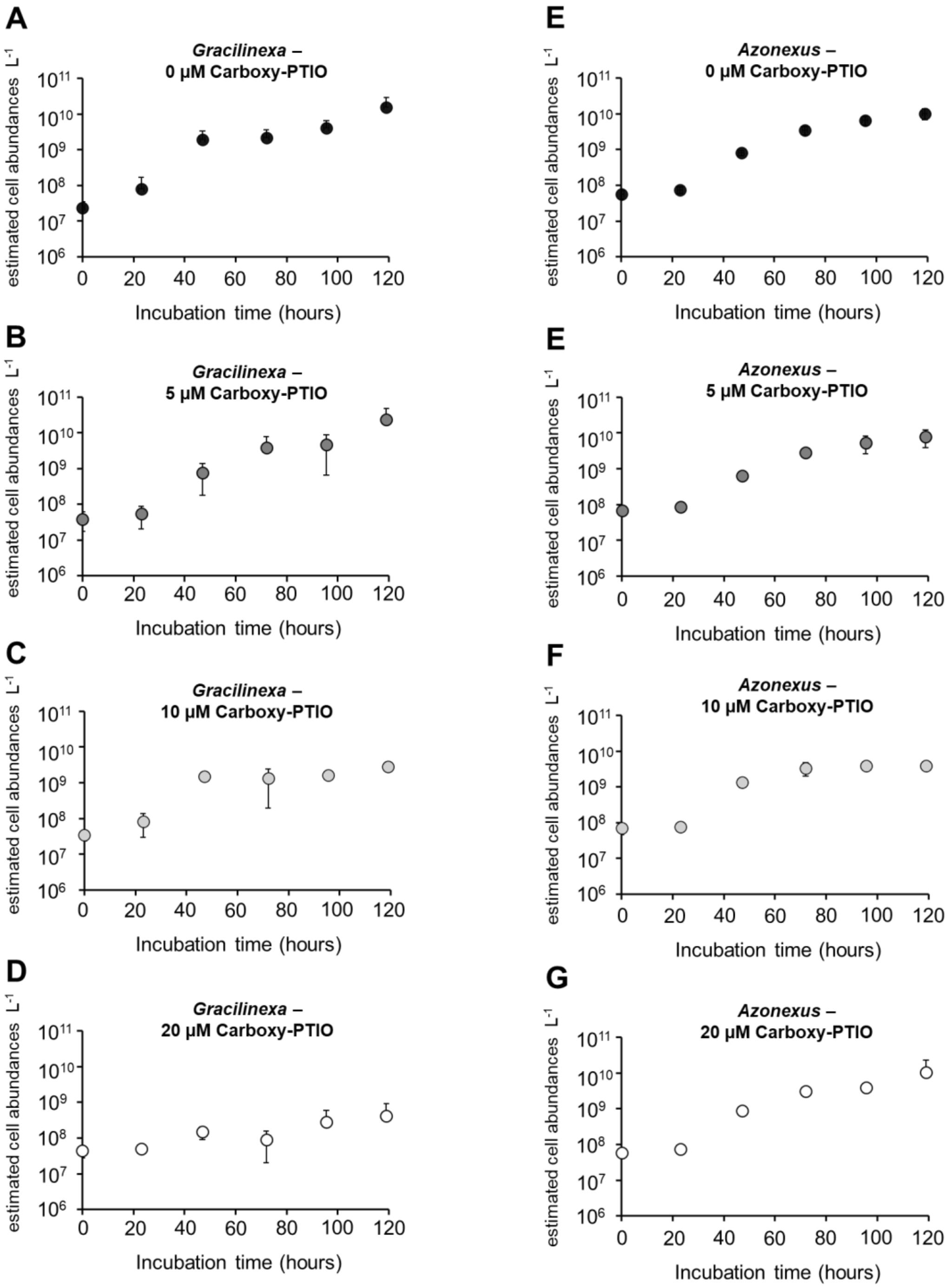


**Supplementary Figure 10:** Growth of “*Cand*. Gracilinexa elegans” $FG1^T$ (A-D) and the host *Azonexus* sp. JB1 (E-G) in the presence of different concentrations of the NO scavenger Carboxy-PTIO (0, 5, 10 and 20 µM). Cultures were grown with 60 µM acetate and 60 µM nitrate, and growth was monitored via qPCR. Estimated cell abundances were calculated based on 16S rRNA gene abundances, assuming one 16S rRNA gene copy per cell for “*Cand*. Gracilinexa elegans” $FG1^T$ and four 16S rRNA gene copies per cell for *Azonexus* sp. JB1. Data points are means (± standard deviation) of three biological replicates, each measured in three replicate qPCR reactions.

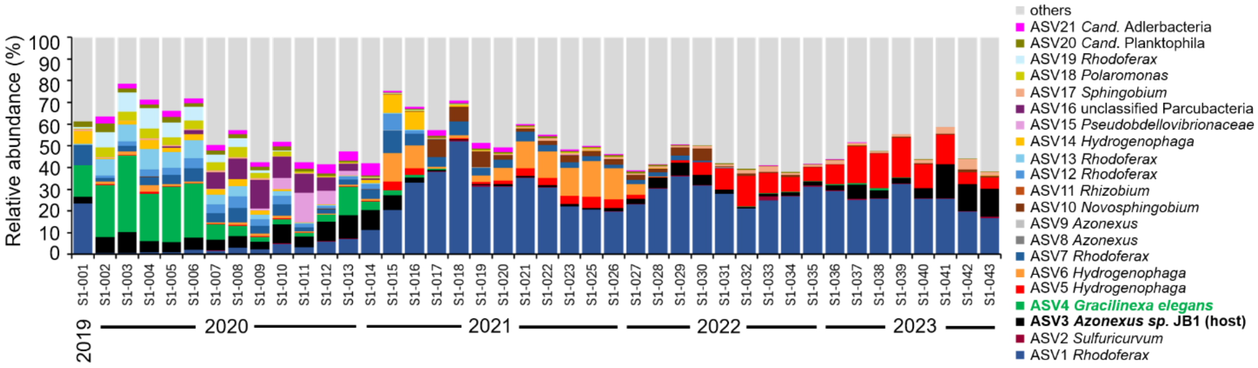


**Supplementary Figure 11:** Temporal changes in bacterial community composition of the groundwater at well S1 between 2020 and 2023, based on 16S rRNA gene targeted amplicon sequencing and resolved at ASV level. Bars represent relative abundances after taxon-specific correction for multiple 16S rRNA gene operons. ASV3 and ASV4 correspond to the host *Azonexus* sp. JB1 and “*Cand*. Gracilinexa elegans” $FG1^T$, respectively.

**Supplementary Table 1:** Quality parameters and taxonomic affiliation of the metagenomic bins obtained from the groundwater enrichment culture 1.4 after 70 of incubation (see Supplementary Figure 1) containing “*Cand*. Gracilinexa elegans” $FG1^T$ (Bin9) and its host *Azonexus* sp. JB1 (Bin2).

| Bin name | length (bp) | no. of contigs | N50 (bp) | GC (%) | C (%) | R (%) | taxonomic affiliation (GTDB) | taxonomic affiliation (NCBI) |
| --- | --- | --- | --- | --- | --- | --- | --- | --- |
| Bin1 | 3136394 | 1672 | 1983 | 65 | 66 | 2 | *Hydrogenophaga* | *Hydrogenophaga* |
| **Bin2** | **4701259** | **48** | **209855** | **58** | **99** | **0** | ***Ferribacterium*** | ***Azonexus*** |
| Bin3 | 4405528 | 1009 | 5204 | 42 | 78 | 3 | *Ferruginibacter* | *Ferruginibacter* |
| Bin4 | 5811524 | 823 | 9746 | 36 | 92 | 1 | *Ferruginibacter* | *Ferruginibacter* |
| Bin5 | 5829259 | 509 | 16480 | 68 | 96 | 1 | *Siculibacillus* | *Siculibacillus* |
| Bin6 | 2532031 | 27 | 255772 | 43 | 99 | 1 | *Sulfuricurvum* | *Sulfuricurvum* |
| Bin7 | 1597305 | 552 | 3005 | 45 | 53 | 2 | *Sediminibacterium* | *Sediminibacterium* |
| Bin8 | 4401027 | 156 | 60583 | 43 | 99 | 0 | *Sediminibacterium* | *Sediminibacterium* |
| **Bin9** | **1450046** | **19** | **146633** | **55** | **100** | **0** | ***Cand*. Gracilibacteria** | ***Cand*. Gracilibacteria, BD1-5** |

**Supplementary Table 2:** Samples names and accession numbers at the European Nucleotide Archive (ENA) for 16S rRNA gene amplicon sequencing data derived from the different enrichment stages of the “*Cand*. Gracilinexa elegans” $FG1^T$ and *Azonexus* JB1 co-culture, and from the source groundwater, as shown in Supplementary Figures 3, 6 and 11, respectively (project number PRJEB123826).

| sample name | sample description | accession number at European Nucleotide Archive |
| --- | --- | --- |
| S1-001 | groundwater, sampling campaign 1 | ERS31112010 |
| S1-002 | groundwater, sampling campaign 2 | ERS31112011 |
| S1-003 | groundwater, sampling campaign 3 | ERS31112012 |
| S1-004 | groundwater, sampling campaign 4 | ERS31112013 |
| S1-005 | groundwater, sampling campaign 5 | ERS31112014 |
| S1-006 | groundwater, sampling campaign 6 | ERS31112015 |
| S1-007 | groundwater, sampling campaign 7 | ERS31112016 |
| S1-008 | groundwater, sampling campaign 8 | ERS31112017 |
| S1-009 | groundwater, sampling campaign 9 | ERS31112018 |
| S1-010 | groundwater, sampling campaign 10 | ERS31112019 |
| S1-011 | groundwater, sampling campaign 11 | ERS31112020 |
| S1-012 | groundwater, sampling campaign 12 | ERS31112021 |
| S1-013 | groundwater, sampling campaign 13 | ERS31112022 |
| S1-014 | groundwater, sampling campaign 14 | ERS31112023 |
| S1-015 | groundwater, sampling campaign 15 | ERS31112024 |
| S1-016 | groundwater, sampling campaign 16 | ERS31112025 |
| S1-017 | groundwater, sampling campaign 17 | ERS31112026 |
| S1-018 | groundwater, sampling campaign 18 | ERS31112027 |
| S1-019 | groundwater, sampling campaign 19 | ERS31112028 |
| S1-020 | groundwater, sampling campaign 20 | ERS31112029 |

**Supplementary Table 2, continued**

| sample name | sample description | accession number at European Nucleotide Archive |
| --- | --- | --- |
| S1-021 | groundwater, sampling campaign 21 | ERS31112030 |
| S1-022 | groundwater, sampling campaign 22 | ERS31112031 |
| S1-023 | groundwater, sampling campaign 23 | ERS31112032 |
| S1-025 | groundwater, sampling campaign 25 | ERS31112033 |
| S1-026 | groundwater, sampling campaign 26 | ERS31112034 |
| S1-027 | groundwater, sampling campaign 27 | ERS31112035 |
| S1-028 | groundwater, sampling campaign 28 | ERS31112036 |
| S1-029 | groundwater, sampling campaign 29 | ERS31112037 |
| S1-030 | groundwater, sampling campaign 30 | ERS31112038 |
| S1-031 | groundwater, sampling campaign 31 | ERS31112039 |
| S1-032 | groundwater, sampling campaign 32 | ERS31112040 |
| S1-033 | groundwater, sampling campaign 33 | ERS31112041 |
| S1-034 | groundwater, sampling campaign 34 | ERS31112042 |
| S1-035 | groundwater, sampling campaign 35 | ERS31112043 |
| S1-036 | groundwater, sampling campaign 36 | ERS31112044 |
| S1-037 | groundwater, sampling campaign 37 | ERS31112045 |
| S1-038 | groundwater, sampling campaign 38 | ERS31112046 |
| S1-039 | groundwater, sampling campaign 39 | ERS31112047 |
| S1-040 | groundwater, sampling campaign 40 | ERS31112048 |
| S1-041 | groundwater, sampling campaign 41 | ERS31112049 |
| S1-042 | groundwater, sampling campaign 42 | ERS31112050 |
| S1-043 | groundwater, sampling campaign 43 | ERS31112051 |
| S1-1-1 | enrichment culture 1.1 after 70 days of incubation | ERS31112052 |
| S1-1-2 | enrichment culture 1.2 after 70 days of incubation | ERS31112053 |
| S1-1-3 | enrichment culture 1.3 after 70 days of incubation | ERS31112054 |

**Supplementary Table 2, continued**

| sample name | sample description | accession number at European Nucleotide Archive |
| --- | --- | --- |
| S1-1-4 | enrichment culture 1.4 after 70 days of incubation | ERS31112055 |
| S1-1-5 | enrichment culture 1.5 after 70 days of incubation | ERS31112056 |
| S1-1-6 | enrichment culture 1.6 after 70 days of incubation | ERS31112057 |
| S1-1-1-29022024 | enrichment culture 1.1 after 106 days of incubation | ERS31112058 |
| S1-1-1-08042024 | enrichment culture 1.1 after 145 days of incubation | ERS31112059 |
| S1-1-1-11062024 | enrichment culture 1.1 after 209 days of incubation | ERS31112060 |
| GM1-1-14062024 | subset of enrichment culture 1.1, 14 days after transfer to synthetic groundwater medium | ERS31112063 |
| GM1-1gr-05072024 | subset of enrichment culture 1.1, 35 days after transfer to synthetic groundwater medium | ERS31112061 |
| GM1-1gr-07082024 | subset of enrichment culture 1.1, 66 days after transfer to synthetic groundwater medium | ERS31112062 |
| GM1-1gr-Azo-19092024 | subset of enrichment culture 1.1, 109 days after transfer to synthetic groundwater medium | ERS31112064 |
| GM1-1gr-Azo-01102024 | subset of enrichment culture 1.1, 121 days after transfer to synthetic groundwater medium | ERS31112065 |
| GM1-1gr-Azo-07102024 | subset of enrichment culture 1.1, 128 days after transfer to synthetic groundwater medium | ERS31112066 |
| GM1-1gr-Azo-08102024 | subset of enrichment culture 1.1, 129 days after transfer to synthetic groundwater medium | ERS31112067 |
| 401-2-F5-1-t8 | subcultivation of GM1-1gr-Azo, 189 days after transfer to synthetic groundwater medium | ERS31112068 |
| P1C8-11042025 | co-culture system obtained after dilution-to-extinction experiment in 96 well plates | ERS31112069 |

### Supplementary Movies:

**Supplementary Movie 1. Extension of a host-attached cell stack of “*Cand*. Gracilinexa elegans” FG1$^T$.** Images from the movie are depicted in Suppl. Fig. 8. Timestamps are in format hh:mm. Scale bar represents 2 µm.

**Supplementary Movie 2. Transmission of “*Cand*. Gracilinexa elegans” FG1$^T$ from host to host in a contact-dependent manner.** Images from the movie are depicted in Figure 3. Timestamps are in format hh:mm. Scale bar represents 4 µm.
